# Toward Bounded Recursive Self-Improvement in Protein Design

**DOI:** 10.64898/2026.12.01.770703

**Authors:** Han Zhang, Chen Tang, Aoran Wang, Mingxiao Li, Jinouwen Zhang, Linghao Kong, Encheng Su, Jianyu Wu, Yulin Li, Zhenyu Yang, Jianyang Zhang, Rong Fu, Hengjie Li, Yizhou Wang, Wanli Ouyang, Shixiang Tang, Lei Bai

## Abstract

Can a protein design model use its own failures to decide what to learn next? We study this question with ProtScribe, a 9B-parameter model that generates protein sequences from natural-language descriptions of desired functions. To broaden the range of functions represented in training, we build a data pipeline that produces approximately 60B tokens of synthetic supervision from 92.71 million TrEMBL sequences retained after near-duplicate removal. We then use a protein knowledge graph to identify the functional requirements the model struggles to satisfy. After an initial stage of reinforcement learning, we combine requirements that the model still fails to meet into new prompts for a second stage. After two stages, ProtScribe reaches a ProTrek validation score of 29.18, exceeding both Claude Opus 5 (25.24)^†^ and the laboratory-data reference (28.44) on the same metric. On the ProteinArena design benchmark, the supervised ProtScribe checkpoint achieves 78.11% mean InterPro recovery among sequences that pass validity filtering. A variant that writes DPLM2 structure codes as part of its reasoning, Structure of Thought, raises novelty substantially while holding structural and functional quality in the same band as the text-only configurations. This training loop provides a concrete step toward recursive self-improvement in protein design by turning the failures of one model checkpoint into training tasks for the next.

## 1. Introduction

Text-conditioned protein design requires a model to map a functional description to a sequence, and its binding constraint is supervision rather than scale. Annotations linking a protein sequence to a function must be established experimentally, so they accumulate far more slowly than protein sequences can be generated; consequently, a curated design corpus covers only a fraction of the functions that a user may specify at inference time. This limitation is visible in the outputs of such models. Fine-tuning on a corpus of experimentally characterised proteins yielded near-zero novelty, a repetition rate above 30%, and reduced InterPro recovery on prompts targeting annotations absent from that corpus, a pattern consistent with ProGen3’s observation that larger protein language models respond most strongly to alignment with laboratory data [1]. This result motivates the comparison made in this work: corpora and curricula at a fixed backbone.

If the annotated data cover only part of the task, the model’s own errors indicate where the missing supervision should be directed. This is the rationale behind recursive self-improvement, in which a system uses its failures to determine what to learn next. The literature separates *bounded* self-refinement, which improves behaviour against a fixed external evaluator, from *open-ended* improvement, which also revises the evaluator and the research process itself [2]. Our system is deliberately of the former kind: a protein knowledge graph indexes the failures, ProTrek and ESMFold supply verification signals that the model cannot generate itself, and an agent constructs each round’s data within those constraints. Two requirements follow, and they shape the rest of the design. Annotation budget should be spent where functional space is thin and where the current model is still wrong. This requirement determines the form of the database: near-redundancy-filtered representatives of TrEMBL, which retain almost every functional neighbourhood while removing duplicates, rather than a uniform sample of the full release. Moreover, a single benchmark score cannot identify which capability is missing, so each prompt must be anchored to a knowledge point and scored along axes that separate validity, structural confidence, functional recovery, and novelty.

**Figure 1.**
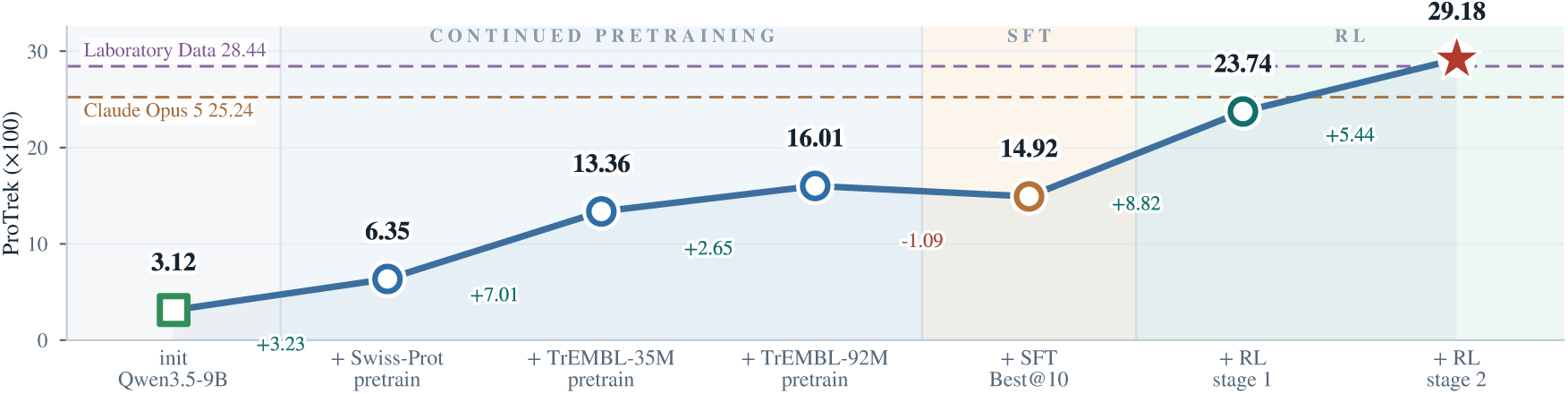
| ProTrek-based validation reward (×100) from the base model through the second RL stage. The three continued-pretraining checkpoints improve by 3.23, 7.01, and 2.65 points, respectively. Supervised fine-tuning (SFT) on the highest-scoring of ten candidates per prompt lowers the score by 1.09 points. The two reinforcement learning (RL) stages increase the score by 8.82 and 5.44 points, respectively. Dashed lines indicate the Laboratory Data (28.44) and Claude Opus 5 (25.24) references. Training budgets differ across successive checkpoints.

We introduce **ProtScribe** to meet both requirements: a 9B model built on Qwen3.5-9B and trained on the coverage-driven database with a defect-indexed, verifier-gated curriculum. Its two RL stages consume prompts generated by the diagnosis rather than a fixed list, and every reported number is tied to the checkpoint that produced it. Our work makes three contributions:

- We construct a data pipeline that reduces 149M TrEMBL sequences to 92.71M representatives via near-duplicate filtering and synthesises approximately 60B tokens of machine-annotated supervision across forward design, reverse identification, and three auxiliary tracks; we further audit, field by field, which UniProt fields can carry which knowledge point (Fig. 4).
- We design a curriculum in which a knowledge graph ranks the knowledge points that the current checkpoint still fails, verifiers gate every synthesised candidate, Best@N filtering targets the weakest 30%, and a second RL stage converts observed failures into recombined compositional prompts, and the supervised stage can additionally be made to reason over structure codes before writing the sequence; the diagnosis thus produces a failure map rather than a scalar.
- We demonstrate the resulting capability on two complementary benchmarks. On the ProteinArena [3] design track, ProtScribe+Filter attains the best mean InterPro recovery in Table 2, outperforming AMix2-dLLM [3] by 15.50 percentage points. On the PDFBench keyword-guided task [4], ProtScribe-CoT achieves the best ProTrek score and the best IPR and GO recovery on all three subsets, surpassing ProDVa [5] and Claude Opus 5 (Appendix Table 5). A third variant, ProtScribe-SoT, carries the reasoning step further by writing DPLM2 structure codes before the sequence (Section 3.5); it reaches 41.12 Novelty-Hard with 74.16 pLDDT and 75.31% recovery, the only system above 40 novelty that holds both axes above 70.

## 2. Related Work

### 2.1. Protein design models and their data dependence

Conditional control in protein design has advanced from functional labels to natural-language descriptions to motif and geometry constraints. ESM3 generated a functional fluorescent protein whose distance from known homologs corresponds to more than 500 million years of natural evolution, at a scale of 2.8B sequences [6]. ProGen3 extended compute-optimal scaling to 46B parameters and 1.5T amino-acid tokens [1]. Pinal showed that language-conditioned design at the 2B scale can be trained on synthetic protein–text pairs [7], and unified multimodal models such as Trion-1 and BioMatrix integrate sequence, structure, and text through a shared backbone [8, 9]. Design capability nevertheless remains bounded by the coverage of the supervised design corpus. The ProteinArena benchmark makes the consequence visible [3]: Trion-1 (BDLM) reports a 62.18% valid-sequence rate, BioMatrix 98.62% validity with 60.32 pLDDT and 31.40 InterPro recovery, and at the extreme Chroma and Qwen3.5-27B reach 100.00% validity with 0.02% and 0.47% recovery. Our work leaves architectures untouched and targets the coverage bottleneck; the difference from comparable data-centric efforts is the indexing of the curriculum by knowledge point, not a new objective.

### 2.2. Recursive self-improvement and verifier-grounded synthesis

A recent survey organizes 1,250 papers along two axes—*what is improved* (behavior, policy, evaluator, research process) and *how closed the loop is*—and argues that the strength of self-improvement is bounded by a *verification hierarchy*: formal verifiers give the strongest signal, intrinsic self-evaluation the weakest, and weak or gameable verifiers produce model and diversity collapse [2]. Domain instances are appearing. EnzymeRSI couples an outer loop that evolves harness assets to an inner loop that develops prediction and selection algorithms, closing a physical feedback cycle through a cloud laboratory [10]; MoLRSI combines recursive improvement with persistent memory for molecular discovery [11]. Synthetic instruction construction established that models can generate their own supervision when a filter supplies the quality signal [12, 13]; our Best@N step is a protein-specific instance with a learned functional verifier in the filtering role. We adopt this framing as a design rationale. The relevant difference from EnzymeRSI is that our loop closes entirely in silico and has no experimental feedback; the relevant similarity is that both depend on the verifier remaining meaningful off the training distribution, which we do not test.

### 2.3. Knowledge graphs and multimodal verifiers

ProTrek aligns sequence, structure, and natural-language function in a shared latent space through contrastive learning and outperforms ESM-2 on nine benchmarks [14]. ESMFold provides structure prediction at roughly six times the speed of AlphaFold2 per model, which makes large-scale structural scoring of generated sequences feasible [15]. In our system the knowledge graph is not a retrieval aid at inference time but an evaluation substrate: 1,078,423 PDB-chain cards link a sequence to GO, InterPro, Pfam, EC and CATH annotations, and each design prompt is anchored to one annotation.

## 3. Methods

### 3.1. Overview

The system comprises two layers (Fig. 2). The data and evaluation infrastructure (Sections 3.2–3.4) consists of a representative sequence collection, a machine-annotated corpus, and an evaluation protocol indexed by knowledge point. The *training curriculum* (Sections 3.5–3.6) uses these knowledge-point evaluations to guide supervised fine-tuning and reinforcement learning. The curriculum automates diagnosis and data selection, whereas the protocol that generates and scores the data is fixed in advance. Algorithm 1 summarizes the proposed refinement procedure; the experiments evaluate a single training trajectory.

**Figure 2.**
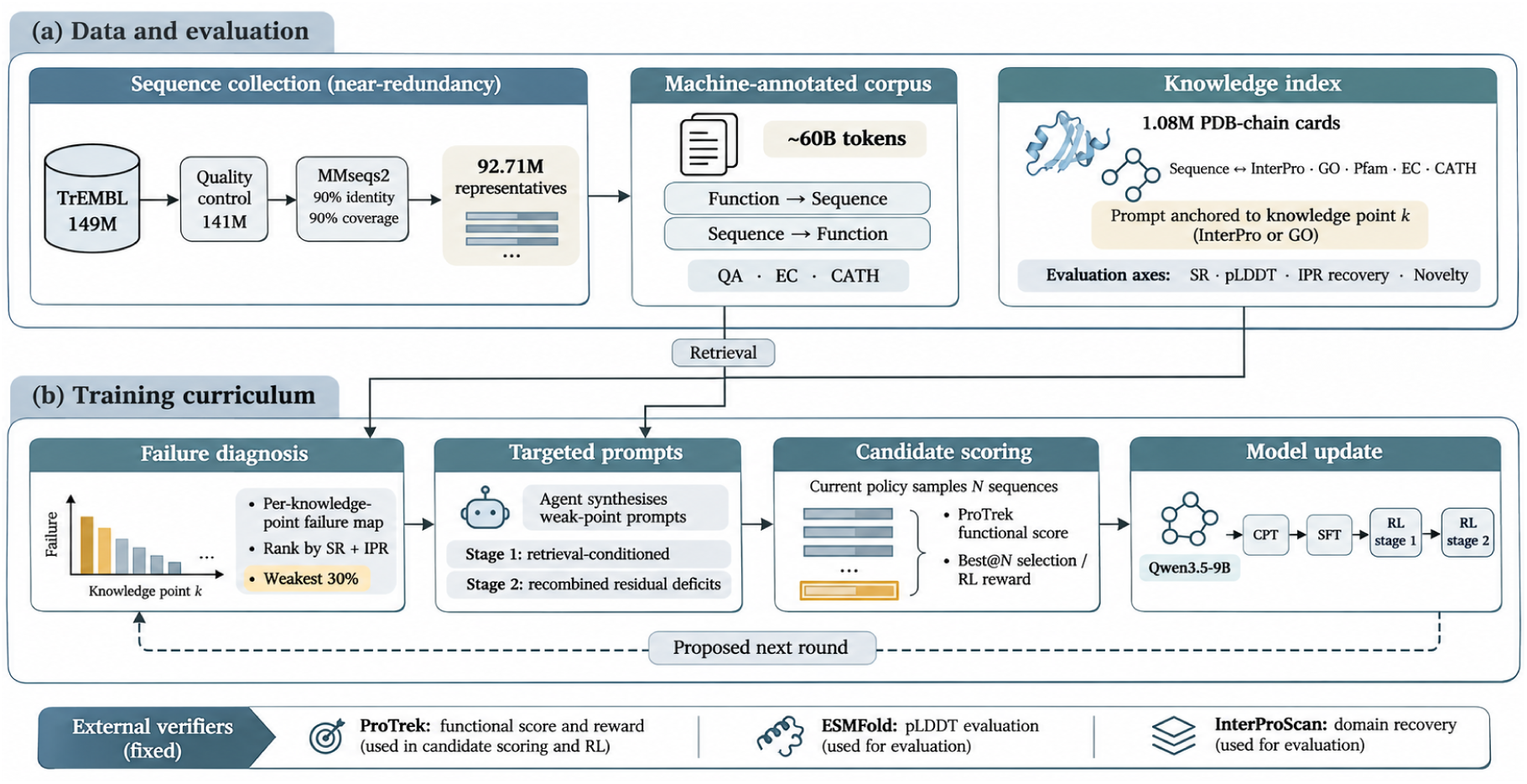
| The system in two layers. (a) Data and evaluation: 149M TrEMBL sequences pass quality control (141M) and MMseqs2 near-redundancy removal at 90% identity and 90% coverage (92.71M representatives), from which a machine-annotated corpus of about 60B tokens is synthesised in both directions. The knowledge index holds 1.08M PDB-chain cards, anchors every prompt to an InterPro or GO knowledge point, and scores each generated candidate on four axes (SR, pLDDT, IPR recovery, novelty). (b) Training curriculum: failure diagnosis ranks knowledge points by SR and IPR recovery and selects the weakest 30%; an agent synthesises prompts for them, retrieval-conditioned in stage 1 and recombined from residual deficits in stage 2; candidates are scored by the external verifiers; and the update closes the loop from CPT through SFT to the two RL stages. ProTrek supplies the functional score and the RL reward, while ESMFold and InterProScan are used for evaluation. The upper layer supplies coverage; the lower layer decides where the next round of training is spent.

### 3.2. Sequence curation and representative sampling

From 149M raw TrEMBL sequences, quality control retains sequences of the 20 standard amino acids, without internal stop codons, and of length in [30, 1024], leaving 141M. Two MMseqs2 stages follow [16]: near-redundancy removal at 90% identity and 90% coverage gives 92.71M representatives, and family-level clustering at 50% identity and 80% coverage gives 35.33M clusters. The pretraining corpus is built from the 92.71M near-redundancy representatives rather than from the smaller family-cluster set: at 90% identity the representatives already remove exact and near duplicates while keeping almost every functional neighborhood, and this is the base the 60B-token corpus

#### Algorithm 1

Proposed bounded refinement procedure

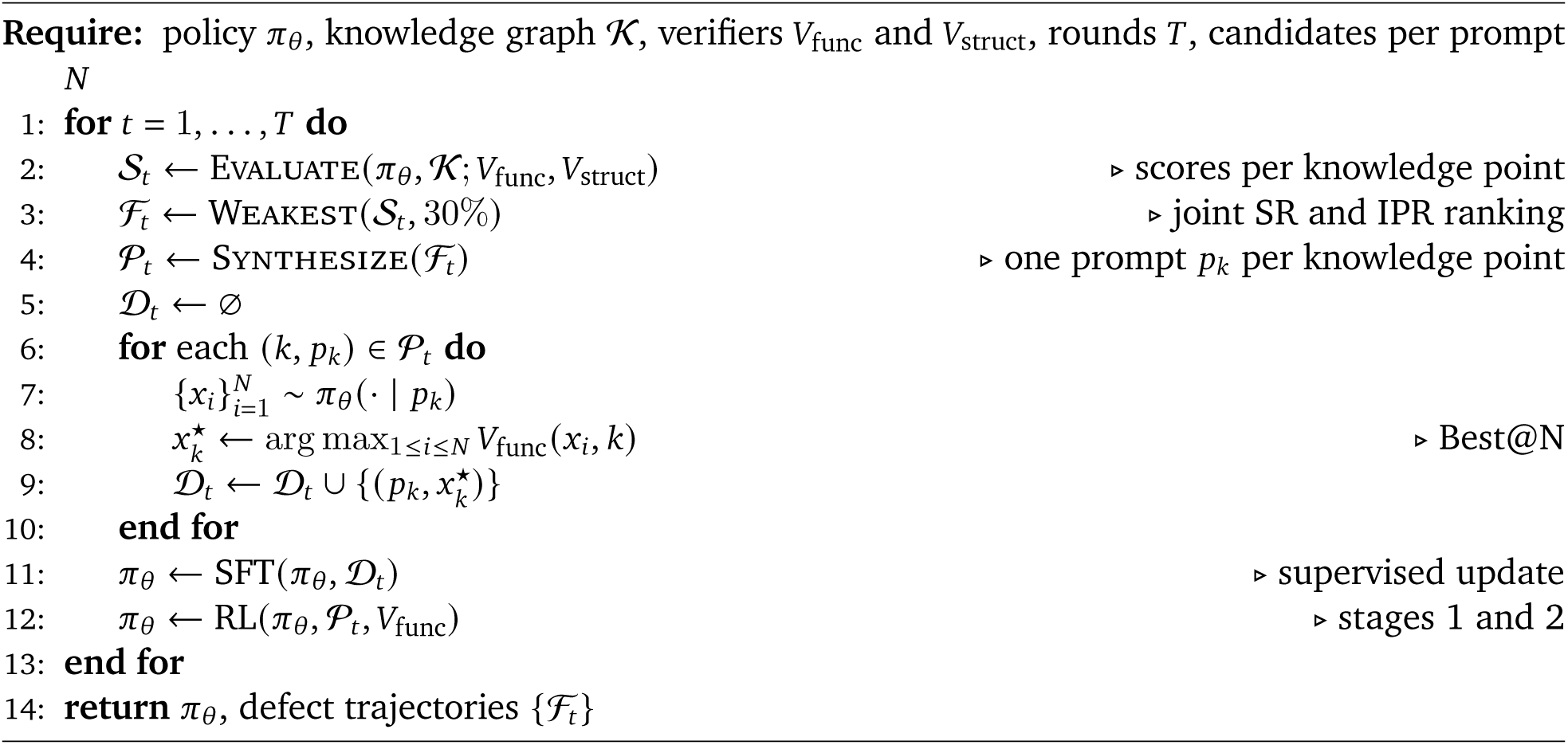

was synthesised from (Table 1, Fig. 3a). Family-level clustering at 50% identity is used for coverage analysis of that base, not as a sampling step in the corpus construction.

**Table 1.** | Construction of the sequence base. Retention is relative to the raw TrEMBL extract. ^†^In the stratified sample each of the 1,599 InterPro entries contributes at least 25 sequences, and 500k unannotated sequences are reserved as a floor. It was analysed for coverage but is not the base the pretraining corpus was synthesised from; that base is the 92.71M near-redundancy representatives in row 2.

| Stage | Criterion | Sequences | Retention |
|---|---|---|---|
| 0. Raw extract | TrEMBL release | 149.00M | 100.0% |
| 1. Quality control | 20 AA, no internal stop, len ∈ [30, 1024] | 141.00M | 94.6% |
| 2. Near-redundancy | MMseqs2, 90% id / 90% cov | 92.71M | 62.2% |
| 3. Family clusters | MMseqs2, 50% id / 80% cov | 35.33M | 23.7% |
| 4. Stratified sample<sup>†</sup> | 1,599 InterPro entries; 500K unannotated | 4.00M | 2.7% |

Fig. 11(a) in the appendix shows the archived circular-layout rendering of the clustered sequence space. It documents cluster structure, not functional coverage, and is included because the compression ratio alone hides what the second pass does: it converts a redundancy-filtered set into a family-level set, and that cluster structure is what the stratified sampler operates on.

### 3.3. Annotated pretraining corpus

The base is paired with machine-generated annotations (IPR, GO, EC, CATH) to form two directions: forward design (functional specification → sequence) and reverse identification (sequence → function). The corpus totals roughly 60B tokens. Its role is a distributional substrate wide enough that a defect-directed curriculum still has functional neighborhoods left to target; without it, diagnosis exhausts the available neighborhoods within a round or two. Row volume is concentrated in two IPR-typed views—35.64% design and 35.48% reverse, together 71.1%—while every other view stays below 8% (Fig. 3b). The corpus is therefore broad in annotation type but strongly imbalanced in volume, which is the imbalance the curriculum addresses at the level of knowledge points rather than by reweighting the global mixture.

**Figure 3.**
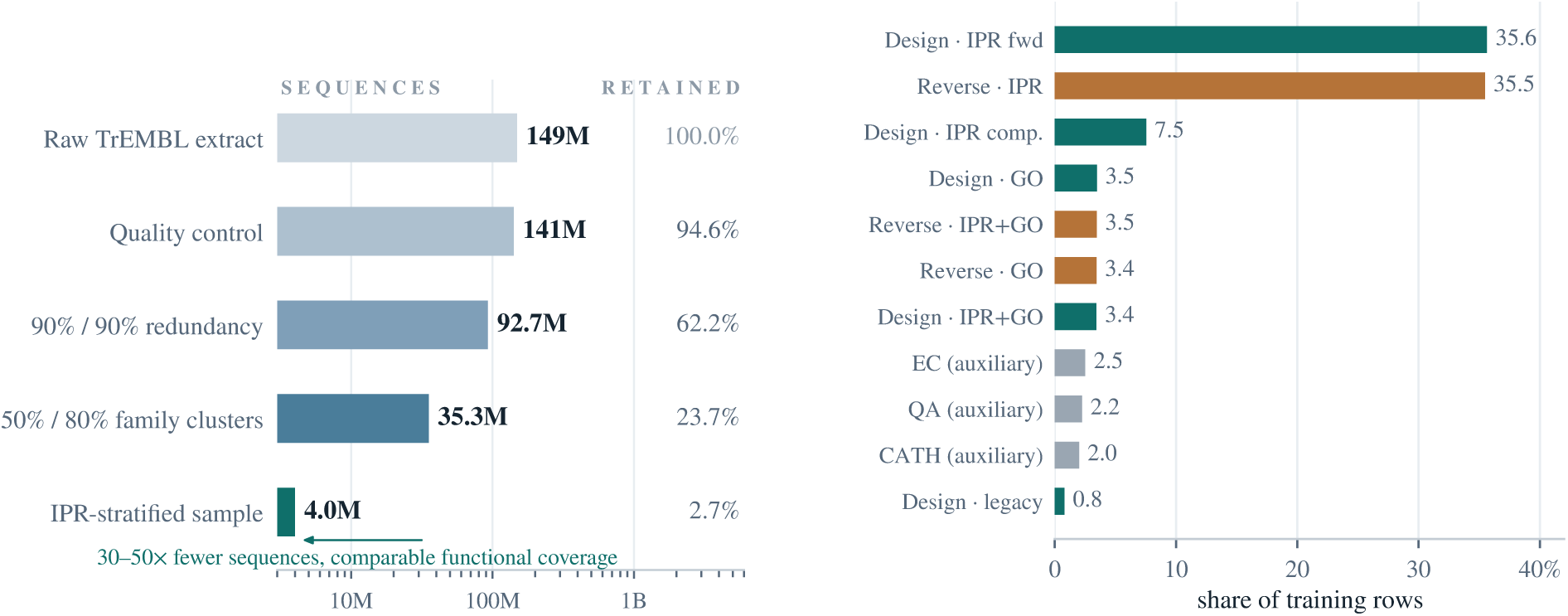
| Representative sequence collection and corpus composition. (a) Compression profile of the sequence base on a logarithmic scale: 149M TrEMBL sequences are reduced through quality control, near-redundancy removal (90% identity / 90% coverage) and family clustering (50% / 80%) to 35.33M clusters, and then stratified-sampled to 4.0M representatives that give each of 1,599 InterPro benchmark entries a minimum coverage and reserve 500k unannotated sequences as a floor (30–50× fewer sequences than the raw 149M extract). The pretraining corpus is synthesised from the 92.71M near-redundancy representatives, not from this stratified sample; the fourth bar is shown because it bounds the coverage that a much smaller base would retain. (b) Composition of the annotated training mixture by view (proportional sample of 798,286 rows from 28.32M; row shares, not unique sequences): two IPR-typed views account for 71.1% of rows and the three auxiliary tracks for 6.75%. Labels give the direction (fwd, description to sequence; reverse, the converse), the anchor (IPR, GO or composite) and the auxiliary track.

### 3.4. Knowledge-graph-indexed evaluation

Each of the 1,078,423 PDB-chain cards links a sequence to GO, InterPro, Pfam, EC, and CATH annotations and a natural-language description [17–19]. A design prompt is anchored to a knowledge point *k*, which is either an InterPro entry or a GO term. Because a knowledge point is only usable if some field in the source database actually carries it, we audited which UniProt fields cover which ProteinArena knowledge point (Fig. 4).

The knowledge graph is what makes this coverage possible, and it is worth stating what it buys. The graph links 1.08M PDB chains to GO, InterPro, Pfam, EC, CATH and free-text descriptions; synthesis then walks the graph and emits supervision at three levels. At the level of *knowledge* it covers the annotation types that the benchmark probes: nine of sixteen QA categories outright, six partially, with residue-level detail preserved as text where the structured field was pruned. At the level of *tasks* the same evidence is rendered in both directions—description to sequence for design, sequence to description for recognition—plus composite prompts that require several conditions at once. At the level of *capability* the design track is indexed by constraint type (family, superfamily, domain, conserved site, active site, binding site, PTM, repeat), which is why 97.1% of the 870 design prompts have a supporting field: the curriculum is generated from the graph’s own edges rather than from a fixed prompt list.

Two consequences follow from the audit. First, coverage is not uniform: the fields we keep carry nine of the sixteen QA categories outright, and the six partial ones degrade in a specific, documented way rather than silently. Second, the one uncovered category—global hydrophobicity—is exactly the kind of property that no single UniProt field exposes, which is why we treat its prompts as a known blind spot rather than as evidence about the model.

**Figure 4.**
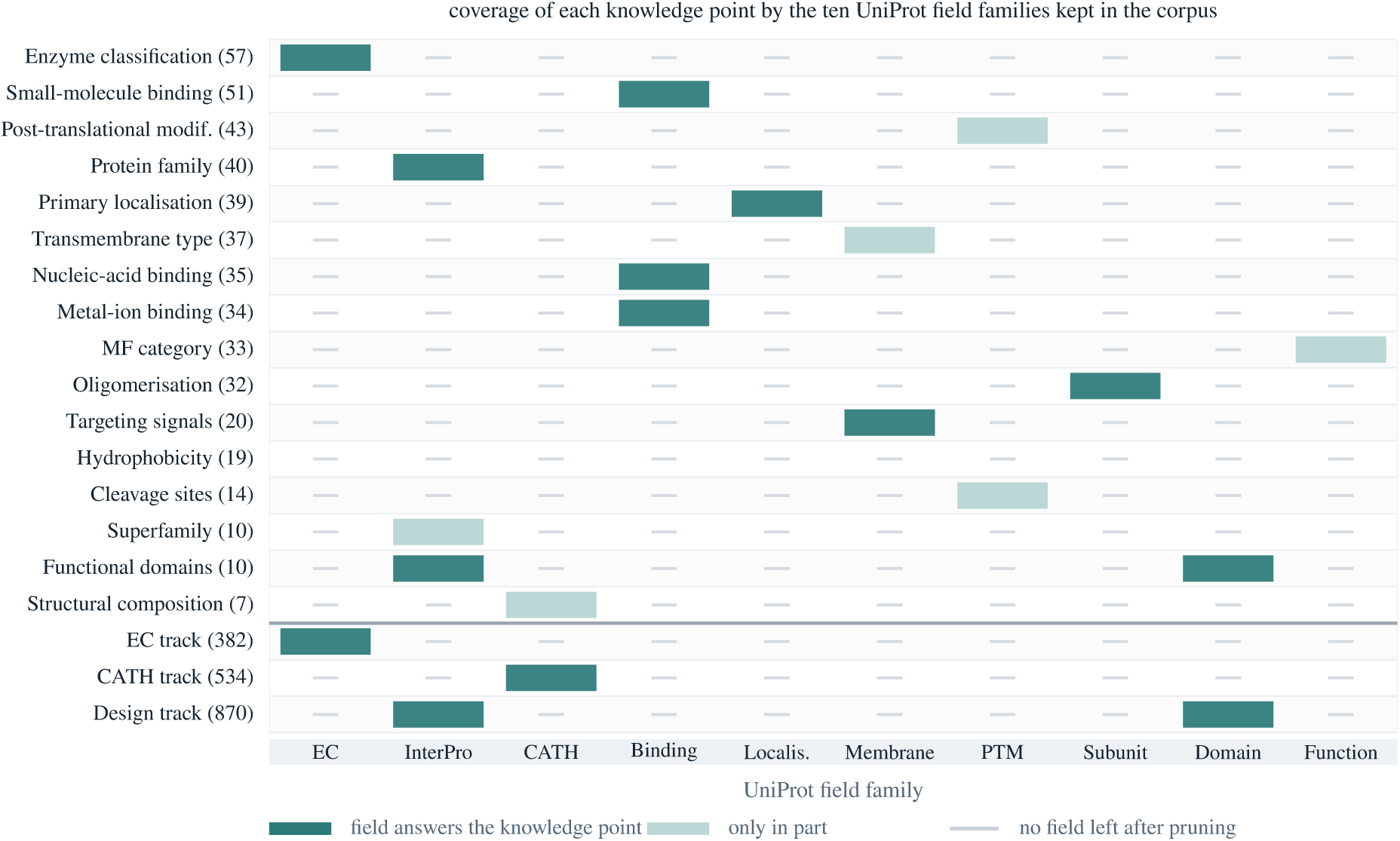
| Which UniProt fields cover which ProteinArena knowledge point. Rows are the knowledge-point categories of ProteinArena—the 16 question-answering (QA) categories and the EC and CATH tracks—with item counts in brackets; columns are the ten UniProt field families kept in the corpus. A solid cell marks a field that answers the knowledge point outright, a pale cell one that answers it only in part (residue-level PTM detail survives only as summary text, transmembrane topology only as per-segment ranges), and a dash a knowledge point for which no field remains after pruning. Nine of the sixteen QA categories are complete, six partial, and one—hydrophobicity—has none; the EC and CATH tracks are fully covered and 97.1% of design prompts have a supporting field.

A generated sequence *x* is scored on four axes:

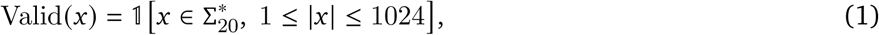

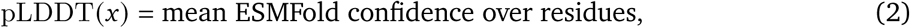

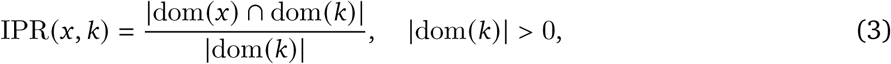

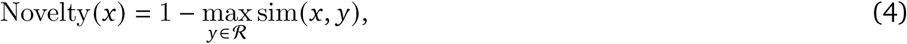

where dom(·) is the set of InterPro domains reported by InterProScan 5.75, Σ_20_ the standard alphabet, and *R* a reference set (the UniProtKB release for sequence novelty; a Swiss-Prot-derived structure set scored with Foldseek for structural novelty). Four details matter for reading the results. (i) the valid-sequence rate SR is the fraction of generated candidates satisfying Valid(*x*); the test only checks alphabet and length, so it carries little information about design quality and we never use it alone. (ii) For a GO-anchored prompt, dom(*k*) is the union of InterPro domains of the annotated members of *k* in the knowledge graph, so GO-anchored recovery is coarser than InterPro-anchored recovery. (iii) *Novelty-Hard* is 1 − max*_y_* sim(*x*, *y*) with the similarity computed against the full reference database, and the per-candidate values are aggregated across the evaluation set with weights equal to candidate multiplicity; it is the strictest of the novelty variants we track. (iv) The output of this protocol is a failure map indexed by knowledge point, not a scalar; that map is what the curriculum consumes.

### 3.5. Verifier-guided supervised fine-tuning

The agent ranks knowledge points by a joint criterion over SR and IPR recovery and selects the weakest 30%. Structural confidence and novelty are not used for selection: pLDDT is a quality axis on which the model is comparatively strong, and novelty is a cost axis we do not optimize (Section 5.2). For each selected point *k* the agent writes a targeted prompt *p_k_*, samples the current policy *N* times, scores candidates with ProTrek, and keeps

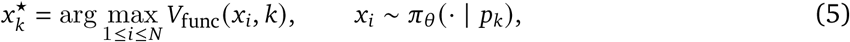

we call this selection rule *Best@N*: sample *N* candidates, keep the one the verifier scores highest. ( *p_k_*, *x_k_*^★^) is written back as SFT supervision. ProTrek scores are therefore used to select the candidates that become supervised fine-tuning data for the next checkpoint. Because ProTrek is a learned model rather than a formal verifier, the strength of this step is bounded by its calibration.

#### Structure of Thought

The pipeline above conditions on functional text only. A variant of the same recipe widens the representation the model reasons with: the corpus is rendered in wiki format with protein structure codes, computed by the DPLM2 tokenizer [20], placed alongside each sequence and its functional description, so that pretraining sees the two modalities jointly rather than as separate views. Supervised fine-tuning then treats those codes as part of the chain of thought. Before emitting the designed sequence the model writes out the structure trace it intends to realize, and the sequence is conditioned on that trace. We refer to this variant as **ProtScribe-SoT**, for Structure of Thought; the two RL stages are then applied to its supervised checkpoint exactly as for the text-only model.

Formally, a record pairs a prompt *p* = ( *p*_1_, . . . , *p*_|_ *_p_*_|_) with an assistant message *u* = (*u*_1_, . . . , *u_T_*) whose span contains the trace. Writing *a_t_* for the *t*-th residue and *c_t_* for its structure code, the supervised stream begins as

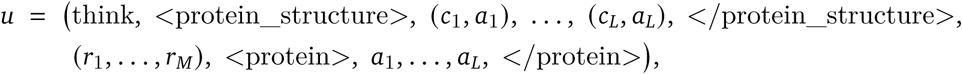

where *c_t_* ∈ *V*_DPLM2_ is a discrete code returned by the frozen tokenizer applied to the reference structure—a learned structure code, not a secondary-structure label—and (*r*_1_, . . . , *r_M_*) is the rationale. The objective is next-token prediction over that span,

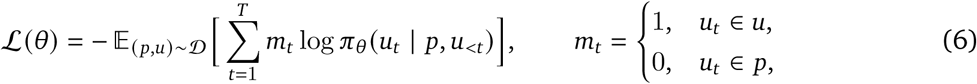

with the prompt tokens masked. Because each structure code precedes the residue it annotates, the trace factorizes position by position,

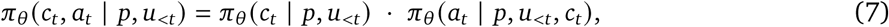

so the sequence is generated under the codes the model has just written. The variant adds no parameters: the codes are extra symbols in the same vocabulary and are scored by the same output head, and at inference they are sampled by the model itself rather than supplied by the tokenizer.

#### Data case of SoT

One supervised record, reproduced in the exact form the model sees it, with the structure block elided in the middle.

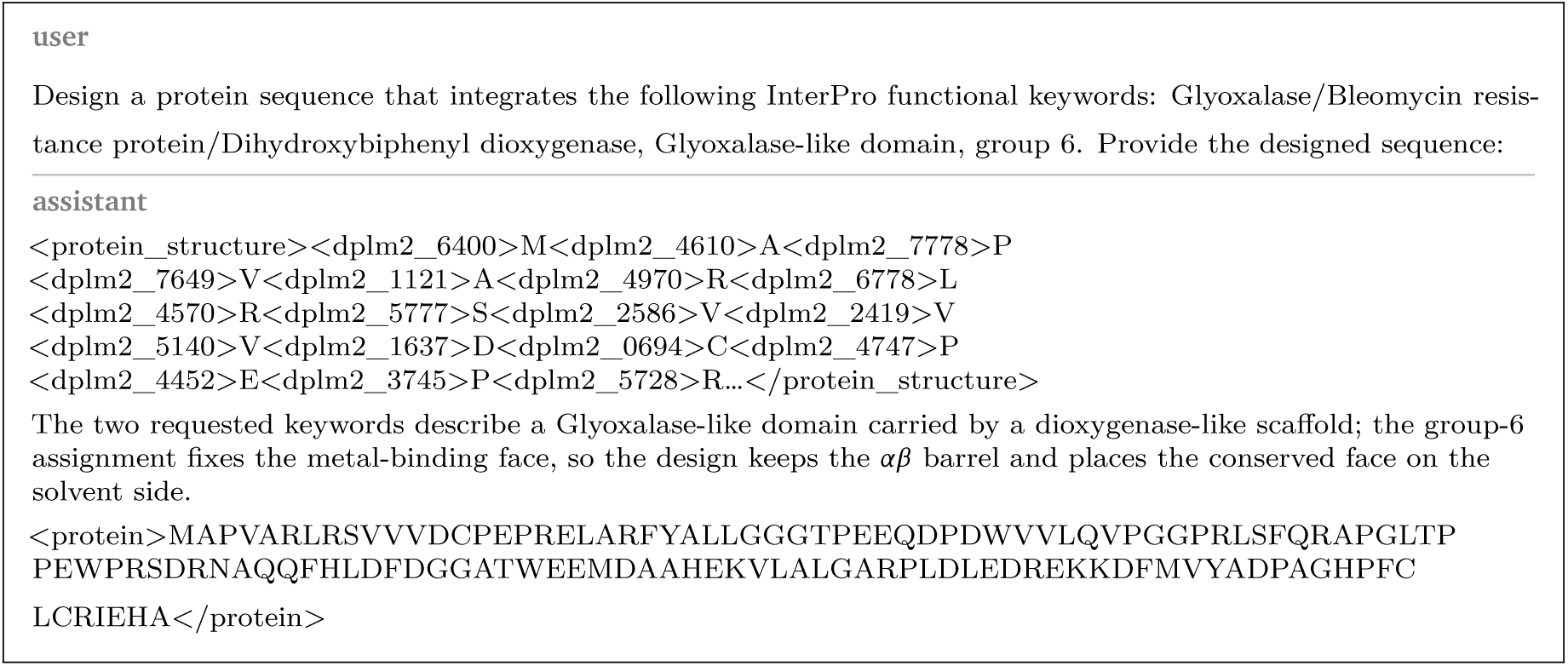

### 3.6. Two-stage reinforcement learning

#### Stage 1: retrieval-conditioned RL

For each knowledge point, relevant training data is retrieved from the corpus to form RL prompts. ProTrek serves as the reward model *R*(*x*, *k*) and the policy is optimized toward higher functional fidelity. This stage operates inside the retrieval distribution.

#### Stage 2: compositional RL

The agent collects the set *F* of knowledge points on which the stage-1 model still fails, pools them, and samples combinations rendered into new prompts; if the model is weak on “class-A enzyme” and on “*β*-sheet fold”, the loop constructs the composite task. Composites are newly constructed combinations of previously identified requirements, so they ask for requirement combinations that no single training prompt requested; RL against ProTrek on them pushes the policy toward requirement combinations the model has not yet been rewarded for. The mechanism requires no additional annotation; it also inherits the limitations of the reward model used to train it.

## 4. Evaluation

### 4.1. Evaluation setup

#### Benchmark and baselines

We evaluate on the design track of ProteinArena [3], which consists of 870 prompts, each specifying a protein by its functional description, and we compare the two ProtScribe configurations against a suite of baselines that accept the same text conditioning: (1) frontier LLMs, including Claude Opus 5, Claude Opus 4.7 and Claude Opus 4.6 [21], Gemini 3.1 Pro Thinking [22], GPT-5.5 [23], DeepSeek-V4-Pro [24], GPT-OSS-120B, GLM-5.1 [25] and Qwen3.5-27B [26]; (2) protein design models, including the sequence-based ProteinDT [27], CFPGen [28] and ProDVa, the structure-based Chroma [29], and the multimodal ESM3 [6] and Pinal [7]; and (3) protein LLMs that were trained on paired sequence–text data, namely AMix2-dLLM and AMix2-AR, and the sequence–structure–text models BioMatrix and Trion-1 in its MDLM and BDLM variants. Models that require an explicit backbone or motif as input are absent from this comparison because they do not take a free-form functional description as the conditioning signal, and their scores would therefore not be comparable on this track. ProteinArena also contains question-answering, enzyme-classification and structure-classification tracks; this report uses the design track only.

#### Generation protocol

Every prompt is decoded with temperature 0.6 and top-*p* 0.95 for at most 2048 tokens, producing ten candidates per prompt, so each configuration is judged on 8,700 candidate sequences. A candidate is counted as valid when it consists of the 20 standard amino acids and has length between 1 and 1024. Valid-sequence rate is computed over all generated candidates; the structural, functional and novelty metrics are computed over the candidates that pass the validity check, with each candidate weighted equally.

#### Metrics

Following the evaluation setup of PDFBench [4], we score the generated sequences with a suite of structural and functional metrics, all on a 0–100 scale, and read them as five separate axes rather than as one ranking. *Structural plausibility* is measured by the ESMFold predicted local distance difference test (pLDDT) [15], which asks whether the sequence folds into a well-defined structure at all. *Functional adherence* is measured as InterPro recovery: each candidate is scanned with InterProScan [30], the recovered domains are compared with the ground-truth InterPro annotations of the prompt’s reference [31], and the score is the fraction of the requested domains that are actually found. *Novelty-Hard* is computed with MMseqs2 [16] as the sequence-level distance between a candidate and its closest known protein, so it is a measured quantity rather than a model-reported one. Two further axes describe the generation itself: *valid-sequence rate* (SR) is the fraction of candidates that contain only the 20 standard amino acids and have length between 1 and 1024, and *Rep2* and *Rep5* are sequence-repetition rates at 2- and 5-residue granularity, for which lower is better, so a model that emits monotonous strings is penalised even when those strings are formally valid. Two of the five axes are therefore cheap to satisfy (validity, pLDDT) and two trade against each other (recovery, novelty), which is why the comparison is read column by column.

#### Model configurations and verifiers

ProtScribe adapts Qwen3.5-9B through continued pretraining on the 60B-token corpus. **ProtScribe+Filter** is the text-only supervised stage, evaluated after the candidate set has been filtered for validity; **ProtScribe-SoT** is its structure-of-thought counterpart, which reasons over DPLM2 structure codes before writing the sequence (Section 3.5) and is then trained with the same two RL stages. The same external tools serve as verifiers during training and as instruments during evaluation: ProTrek [14] supplies the functional score that also acts as the RL reward, ESMFold supplies pLDDT, and InterProScan supplies domain recovery. Because the reward and one of the reported metrics come from the same model, the ProTrek column measures how far a configuration has been optimized against that scorer, whereas pLDDT and InterPro recovery are computed by tools the policy never trains against.

### 4.2. Main comparison

Table 2 reports design metrics for 22 configurations, and Fig. 5 plots the structural and functional axes against each other. The rows fall into two broad groups: systems that fold confidently but recover few of the required domains, and systems that recover more at lower structural confidence. Our configurations occupy the high-pLDDT, high-recovery corner; novelty is the axis on which they score lowest, and the paragraphs below treat each axis in turn.

**Figure 5.**
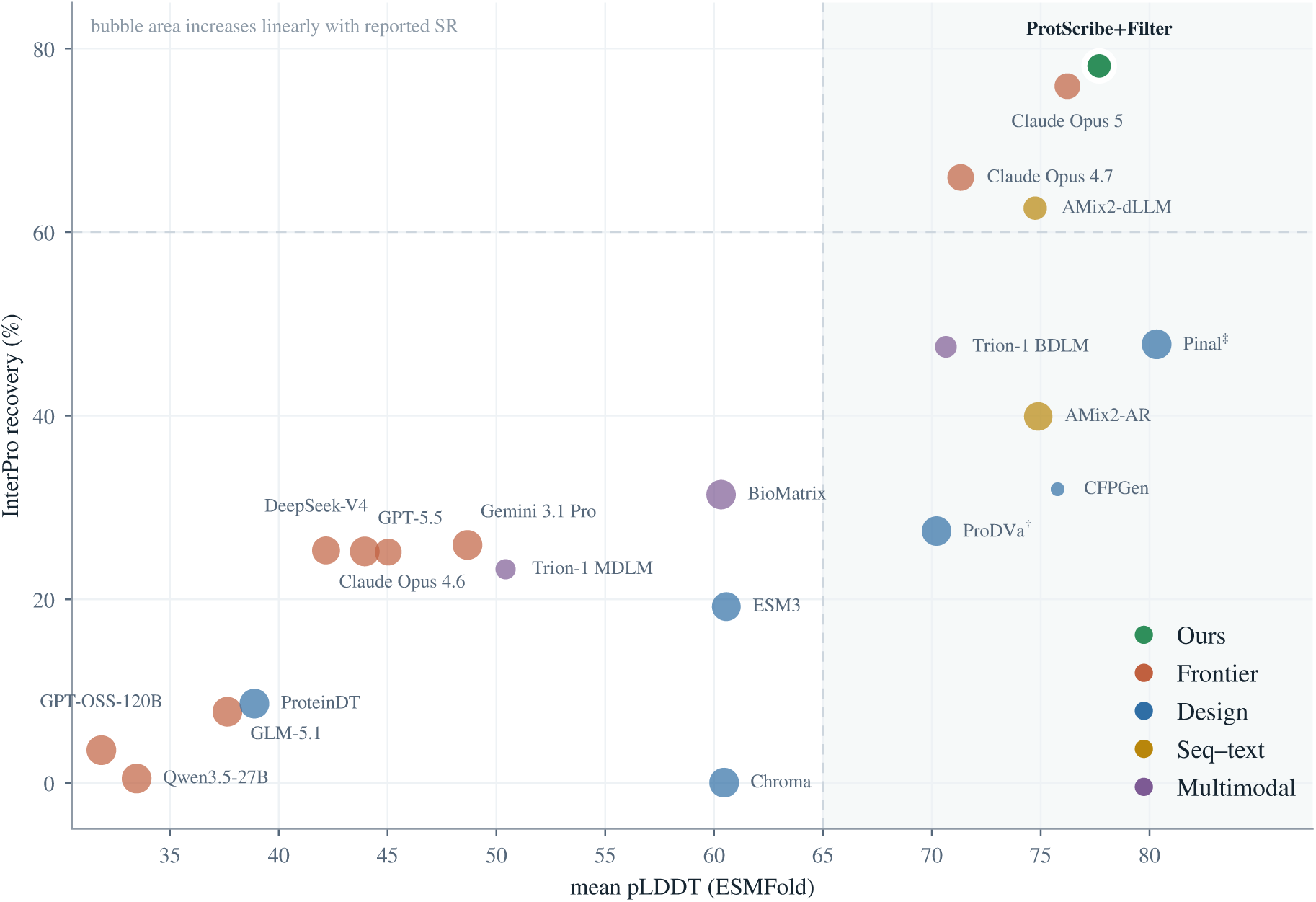
| Mean ESMFold pLDDT and InterPro recovery for the 21 text-only configurations of Table 2; the structure-of-thought row is omitted here and appears in Fig. 6. Marker area increases linearly with the reported valid-sequence rate for every system; the ProtScribe+Filter point is outlined more heavily so that it is identifiable. Dashed guides mark pLDDT = 65 and InterPro recovery = 60%; the shaded band covers pLDDT ≥ 65. ProtScribe+Filter has the highest reported recovery (78.11%), and Pinal has the highest reported pLDDT (80.33).

#### Structural confidence does not track function

Pinal has the highest mean pLDDT in the table (80.33) but recovers only 47.78% of the required domains; CFPGen folds almost as confidently (75.78) and recovers 31.99%. Ten systems reach a mean pLDDT of at least 65, and five of them also recover 60% or more of the required domains: Claude Opus 5, Claude Opus 4.7, AMix2-dLLM, and our two configurations. Structural confidence is cheap to obtain and, on this benchmark, largely uncorrelated with function.

**Table 2.**
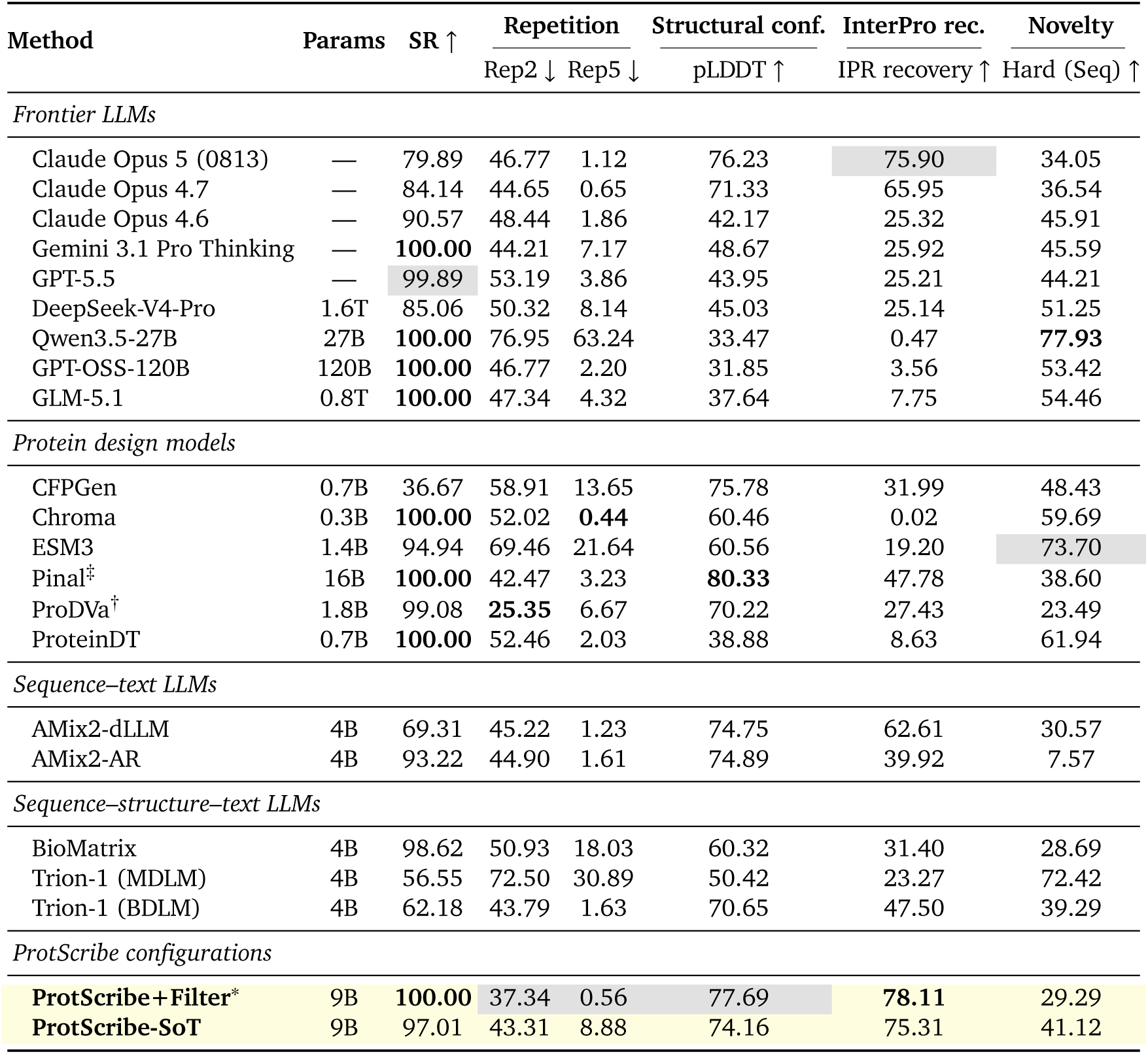
| Text-conditioned protein design on ProteinArena. All metrics are on a 0–100 scale. Results cover all 870 prompts in the ProteinArena design track. Yellow rows indicate the two ProtScribe configurations. In each metric column the bold value is the best and the shaded cell the second best, ties included; arrows in the header give the direction, so higher is better except for the two repetition rates; “—” is unavailable. Valid-sequence rate is computed over all generated candidates, except for ProtScribe+Filter, for which it is computed over the retained candidates; InterPro recovery, pLDDT and novelty are averaged over the sequences that pass that filter. Public rows above the second rule reproduce Table 4 of Lu et al. [8]; Claude Opus 5 (0813) is an additional frontier reference measured on the same 870 prompts. ‡: likelihood-ranked best-of-10. †: pLDDT on 819 sequences. ^∗^: the candidate set is filtered for validity, so the SR of this row is quoted after filtering (100.00%), and its recovery, pLDDT and novelty are computed on the retained candidates.

| **Method** | **Params** | **SR** ↑ | **Repetition** |  | **Structural conf.** | **InterPro rec.** | **Novelty** |
|  |  |  | Rep2 ↓ | Rep5 ↓ | pLDDT ↑ | IPR recovery ↑ | Hard (Seq) ↑ |
|---|---|---|---|---|---|---|---|
| *Frontier LLMs* |  |  |  |  |  |  |  |
| Claude Opus 5 (0813) | — | 79.89 | 46.77 | 1.12 | 76.23 | 75.90 | 34.05 |
| Claude Opus 4.7 | — | 84.14 | 44.65 | 0.65 | 71.33 | 65.95 | 36.54 |
| Claude Opus 4.6 | — | 90.57 | 48.44 | 1.86 | 42.17 | 25.32 | 45.91 |
| Gemini 3.1 Pro Thinking | — | **100.00** | 44.21 | 7.17 | 48.67 | 25.92 | 45.59 |
| GPT-5.5 | — | 99.89 | 53.19 | 3.86 | 43.95 | 25.21 | 44.21 |
| DeepSeek-V4-Pro | 1.6T | 85.06 | 50.32 | 8.14 | 45.03 | 25.14 | 51.25 |
| Qwen3.5-27B | 27B | **100.00** | 76.95 | 63.24 | 33.47 | 0.47 | **77.93** |
| GPT-OSS-120B | 120B | **100.00** | 46.77 | 2.20 | 31.85 | 3.56 | 53.42 |
| GLM-5.1 | 0.8T | **100.00** | 47.34 | 4.32 | 37.64 | 7.75 | 54.46 |
| *Protein design models* |  |  |  |  |  |  |  |
| CFPGen | 0.7B | 36.67 | 58.91 | 13.65 | 75.78 | 31.99 | 48.43 |
| Chroma | 0.3B | **100.00** | 52.02 | **0.44** | 60.46 | 0.02 | 59.69 |
| ESM3 | 1.4B | 94.94 | 69.46 | 21.64 | 60.56 | 19.20 | 73.70 |
| Pinal<sup>‡</sup> | 16B | **100.00** | 42.47 | 3.23 | **80.33** | 47.78 | 38.60 |
| ProDVa<sup>†</sup> | 1.8B | 99.08 | **25.35** | 6.67 | 70.22 | 27.43 | 23.49 |
| ProteinDT | 0.7B | **100.00** | 52.46 | 2.03 | 38.88 | 8.63 | 61.94 |
| *Sequence–text LLMs* |  |  |  |  |  |  |  |
| AMix2-dLLM | 4B | 69.31 | 45.22 | 1.23 | 74.75 | 62.61 | 30.57 |
| AMix2-AR | 4B | 93.22 | 44.90 | 1.61 | 74.89 | 39.92 | 7.57 |
| *Sequence–structure–text LLMs* |  |  |  |  |  |  |  |
| BioMatrix | 4B | 98.62 | 50.93 | 18.03 | 60.32 | 31.40 | 28.69 |
| Trion-1 (MDLM) | 4B | 56.55 | 72.50 | 30.89 | 50.42 | 23.27 | 72.42 |
| Trion-1 (BDLM) | 4B | 62.18 | 43.79 | 1.63 | 70.65 | 47.50 | 39.29 |
| *ProtScribe configurations* |  |  |  |  |  |  |  |
| **ProtScribe+Filter**<sup>\*</sup> | 9B | **100.00** | 37.34 | 0.56 | 77.69 | **78.11** | 29.29 |
| **ProtScribe-SoT** | 9B | 97.01 | 43.31 | 8.88 | 74.16 | 75.31 | 41.12 |

#### Higher novelty costs both other axes

Eight systems score above 50 on Novelty-Hard, and none of them exceeds 25.14% InterPro recovery; their mean pLDDT tops out at 60.56. A model that emits diverse, unrelated sequences scores well on novelty by construction, and the price is visible on both other axes. Our configurations sit at 29.29–41.12 on the reported ×100 novelty scale and recover 75.31–78.11%; that is the trade we chose, it is the price we state rather than hide (Section 5.2), and it is why we do not put novelty inside the reward. The balance is adjustable at sampling time: in our experiments, raising the decoding temperature from 0.6 to 1.0 increases Novelty-Hard substantially while costing part of the structural and functional quality, so a user who wants more diverse designs can take that trade without retraining.

#### Novelty can be bought with repetition

Read together with Rep5, the upper part of that column is mostly a symptom rather than a capability. The three most novel systems outside this work— Qwen3.5-27B at 77.93, ESM3 at 73.70 and Trion-1 (MDLM) at 72.42—carry Rep5 of 63.24, 21.64 and 30.89, one to two orders of magnitude above the sub-1% values of the well-behaved rows. A model that repeats a motif can look far from known proteins in a distance metric while producing little that is new, so a high novelty score in that region is easily inflated by low-complexity output; this is why we read the column next to Rep5 rather than on its own. The same band is also where functional quality collapses: of the thirteen systems above 40 on Novelty-Hard, every one but ProtScribe-SoT tops out at 60.56 pLDDT (ESM3) or 31.99% InterPro recovery (CFPGen). ProtScribe-SoT is the only system in that band that holds both axes at once, at 74.16 pLDDT and 75.31% recovery, which is what distinguishes its novelty from the rest of the group.

#### Structure tokens as reasoning

The mechanism behind that exception is the reasoning channel itself. ProtScribe-SoT writes a structural plan before committing to a sequence (Section 3.5), so the design is conditioned on an explicit fold rather than on the prompt alone; 63.82% of its designs exceed 70 pLDDT and its ProTrek score is 26.24 over 7,865 scored candidates. The costs fall elsewhere: Rep5 rises to 8.88 against 0.56 and Rep2 to 43.31 against 37.34, so it is a different operating point rather than a drop-in replacement, and it is quoted at temperature 0.2 rather than 0.6.

#### A 100% valid-sequence rate is easy and carries little information

Five systems report 100% validity with InterPro recovery below 9%—Chroma 0.02%, Qwen3.5-27B 0.47%, GPT-OSS-120B 3.56%, GLM-5.1 7.75%, ProteinDT 8.63%—because the test only checks the alphabet and the length (Section 3.4). Ours is not a validity headline either: ProtScribe+Filter reaches 100.00% on retained candidates, and the 78.11% recovery of that row is measured on those candidates rather than on the raw generation pool.

#### The closest public comparison

Claude Opus 5 is the only published system within reach on both structure and function, and the filtered configuration is ahead on five of the six columns: validity 100.00 against 79.89, Rep2 37.34 against 46.77, Rep5 0.56 against 1.12, pLDDT 77.69 against 76.23, and recovery 78.11 against 75.90. Novelty is the exception (29.29 against 34.05), which is the same trade as above. The public rows are reproduced from a single published table, so these are contrasts between reported values rather than a controlled head-to-head.

Figure 6 compares the two ProtScribe configurations (ProtScribe+Filter and ProtScribe-SoT) with AMix2-dLLM, BioMatrix, and Trion-1 (BDLM). ProtScribe-SoT attains the highest Novelty-Hard score of the five profiles shown (41.12, against 29.29 for ProtScribe+Filter and 39.29 for the closest reference, Trion-1 (BDLM)), and it keeps pLDDT at 74.16 and recovery at 75.31%, so the gain is not bought from the other two axes. ProtScribe+Filter has the highest reported pLDDT and InterPro recovery among the five. Its validity is quoted after filtering and so reads 100%.

**Figure 6.**
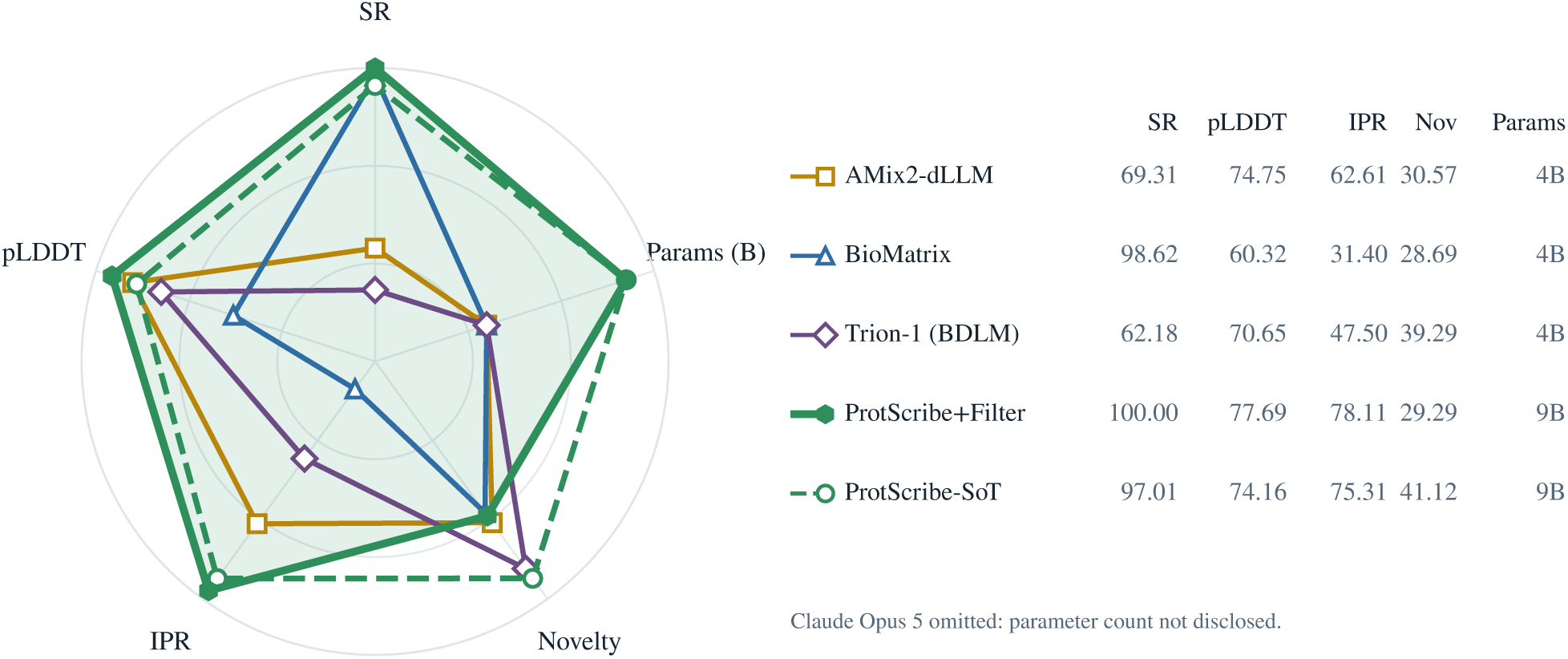
| Five design profiles with model size. The radar shows valid-sequence rate (SR, 50–100), mean pLDDT (40–80), InterPro recovery (IPR, 25–80), Novelty-Hard (0–45), and parameter count in billions (0–10B). Each axis uses its own scale. The right panel reports the underlying values, with the Params column given in B. Both ProtScribe configurations have 9B parameters, and each reference in the panel has 4B. Both are 9B models; the plotted values are those of Table 2. Claude Opus 5 appears in Table 2 and Fig. 5, where its undisclosed parameter count is unnecessary.

**Figure 7.**
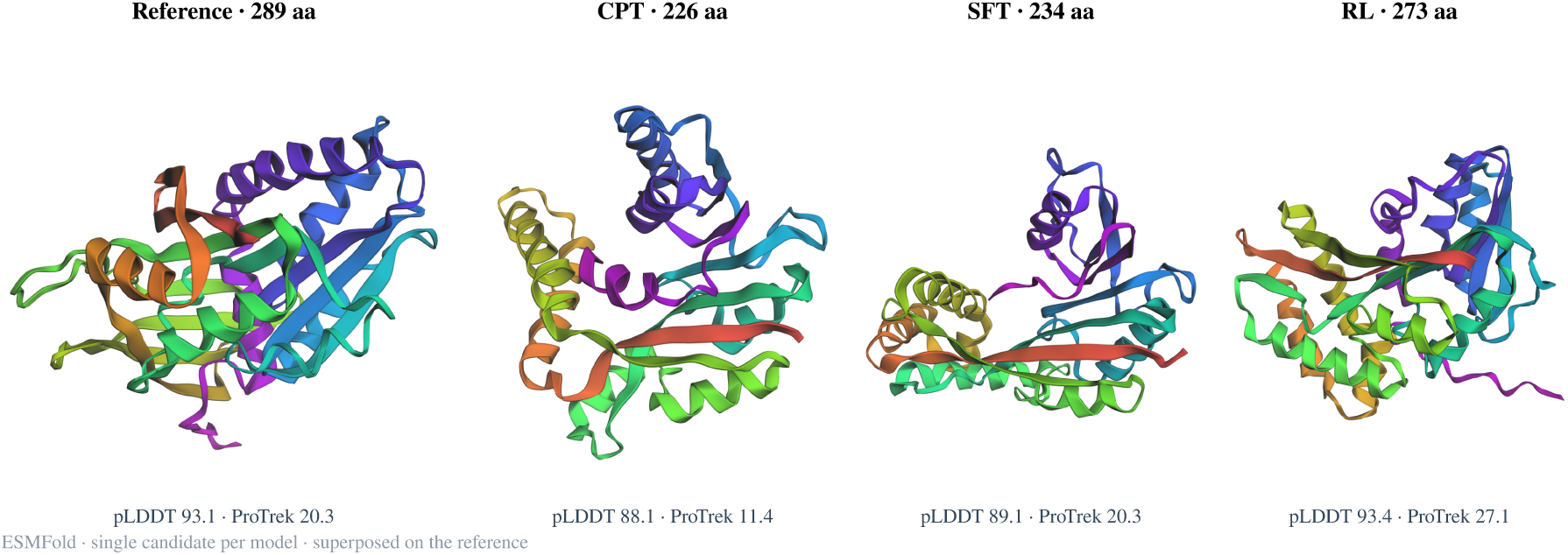
| Chain of structures for one design prompt: methyltransferase domain 25 within the Sadenosyl-L-methionine-dependent methyltransferase superfamily. The reference structure is shown large on the left and the three model outputs to its right, each panel titled with the model and sequence length; cartoons are coloured from the N-terminus (blue) to the C-terminus (red) rather than by secondary structure, which makes fold topology and length differences comparable across panels. Every structure is an ESMFold prediction of the best-by-pLDDT of ten candidates from that model, superposed on the reference by a Kabsch fit over C*α* atoms (C*α* RMSD 20–23 Å), and all panels share one orientation and scale. The shown candidates score 88.1, 89.1 and 93.4 pLDDT against 93.1 for the reference, with pair-level ProTrek 11.4 (CPT), 20.3 (SFT) and 27.1 (RL) against 20.3 for the reference. The best-folding candidate is not the most functional one for either of our models: the best CPT candidate by ProTrek reaches 30.5 and another SFT candidate 30.4, both at lower pLDDT. The prompt is one of the 17 of 870 on which RL exceeds SFT by more than four pLDDT points, so this is a favourable case, not the average effect.

### 4.3. Training-stage trajectory

The ProTrek validation reward, quoted as a fraction here and on a ×100 scale in Fig. 8, increases from 0.1492 after SFT to 0.2374 after retrieval-conditioned RL and to 0.2918 after compositional RL (Table 3 and Fig. 8)^1^. A separate run initialized from continued pretraining moves from 0.1601 to 0.1658 over the same number of RL steps. The reward function and optimizer are held fixed across the two RL stages, and compositional prompts add a further 5.44 points on top of the retrieval-conditioned stage. Section 4.4 reports structural confidence, recovery and validity for the four checkpoints of this trajectory. On the ×100 scale of Fig. 8 the final value is 29.18. The two dashed references in that figure sit at 28.44 (laboratory data) and 25.24 (Claude Opus 5)^2^. Both reference values lie below the final logged reward.

**Figure 8.**
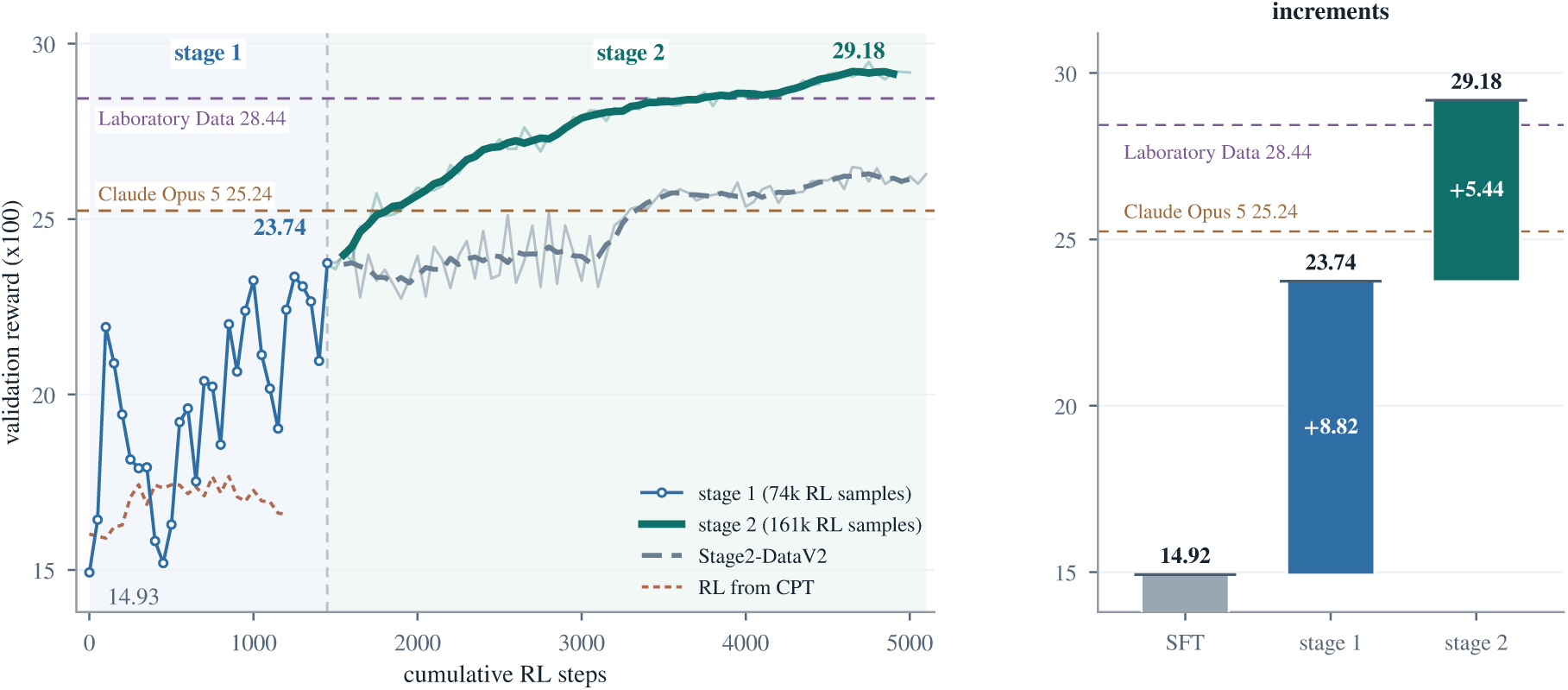
| Validation reward along one training trajectory, in the ×100 units used throughout this report (Table 3 reports the same numbers as fractions). (a) Retrieval-conditioned RL and compositional RL; thin lines are per-checkpoint values and the thick line is a 5-point mean. The dashed line for the run initialized from continued pretraining and the dash-dotted Stage2-DataV2 run are shown for context (Section 4.3). (b) Decomposition of the increments: 14.92 → +8.82 → +5.44 → 29.18, against two horizontal references: Laboratory Data at 28.44 and Claude Opus 5 at 25.24. The stage-2 increment coincides with a change of prompt distribution and with additional optimization; the figure does not separate the two.

**Table 3.** | ProTrek-based validation reward for the SFT stage, the two successive RL stages, and a separate run initialized from continued pretraining. Changes are measured relative to the preceding checkpoint in the corresponding run. The second RL stage changes both the prompt distribution and the optimization budget.

| Stage | Reward | Δ | Training configuration |
|---|---|---|---|
| Supervised fine-tuning | 0.1492 | — | initialization for stage 1 |
| RL from continued pretraining | 0.1658 | +0.0057 | separate run (74k samples) |
| RL stage 1 | 0.2374 | +0.0882 | retrieval-conditioned 74k prompts |
| RL stage 2 | 0.2918 | +0.0544 | compositional 161k prompts |

### 4.4. Performance by training stage and baseline prompt difficulty

A single benchmark mean hides where a training stage pays off. We split the 870 prompts into a hard group (the 261 with the lowest baseline ProTrek score) and an easy group (the remaining 609), and compare the four stages on each (Fig. 9). This split selects the bottom 30% of *prompts* by baseline ProTrek score; it is not the weakest-30% set of *knowledge points* that the curriculum targets in Section 3.5, which is ranked by valid-sequence rate and InterPro recovery instead.

**Figure 9.**
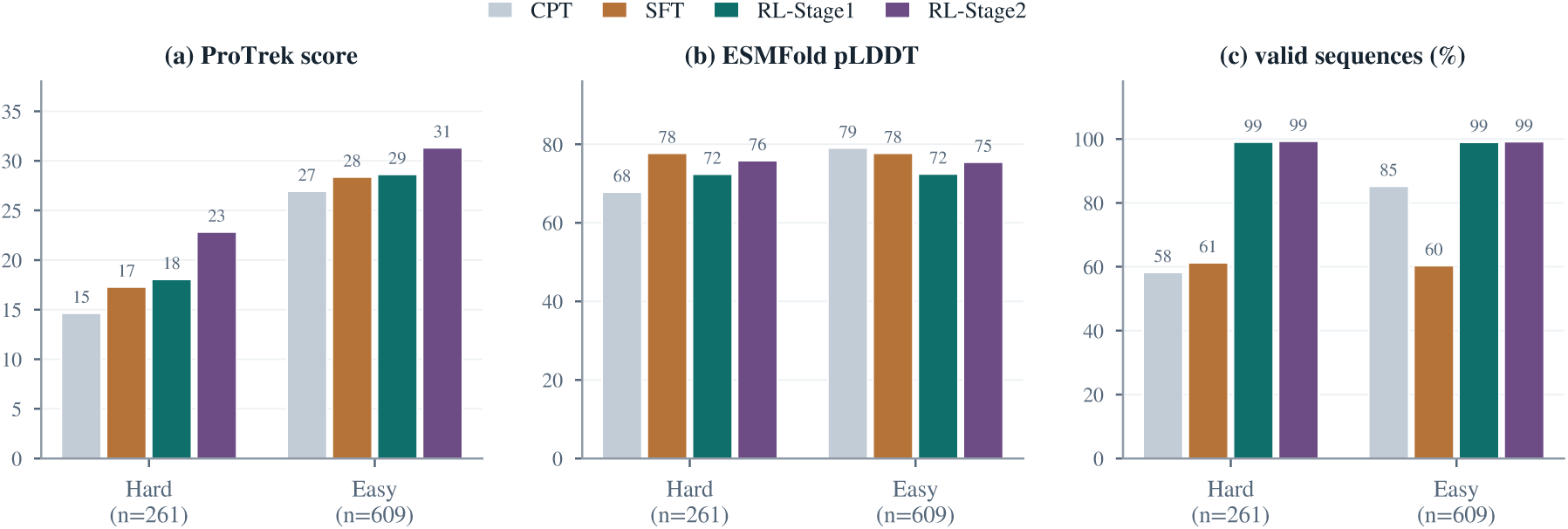
| Hard and easy prompts across the four reported stages (870 prompts, ten candidates each; the hard group is the bottom 30% by baseline ProTrek score). (a) ProTrek score; (b) ESMFold pLDDT; (c) fraction of candidates that pass validity filtering. Stage 1 is retrieval-conditioned RL and stage 2 is the compositional one. Group means for CPT and SFT follow the supervised-run report; the two RL stages are recomputed from per-candidate archives under the same prompt grouping. All six values come from this one generation batch, so they are not interchangeable with per-run delivery counts from other batches (the sampling configuration is listed in Appendix A).

The hard group is where the training stages separate. ProTrek rises from 14.6 on the baseline to 17.3 after SFT, 18.0 after stage 1 and 22.8 after stage 2, while the easy group moves from 26.9 to 31.3 over the same sequence—so the late stages keep adding functional score precisely where the model started weakest. Validity does not follow the same path: it rises from 58.2% to 61.2% on the hard group and then to a plateau near 99% once RL begins, while the easy group pays for the same gain, dropping from 85.2% to 60.3% at the SFT stage before recovering to 99%.

pLDDT is the axis that does not follow either trend: it improves with SFT on the hard group (67.8 to 77.7), falls under RL (72.4) and recovers partly in stage 2 (75.8). From RL stage 1 to stage 2, mean ProTrek scores increased by 4.78 points in the lower-baseline group and 2.68 points in the higher-baseline group. Mean pLDDT increased in both groups, and sequence validity remained near 99%.

## 5. Discussion

### 5.1. Design rationale and what transfers

The distinction between bounded refinement and open-ended improvement motivates the use of fixed external scoring models [2]: ProtScribe consults them during candidate selection and RL, and never lets the model revise the evaluator itself. Measuring what that loop actually buys would require independent functional evaluation and controlled comparisons across repeated rounds.

Three components are reusable independently of our numbers. The curation pipeline carries over to any design task that arrives with hierarchical annotations. The knowledge-graph-indexed protocol transfers as an evaluation substrate: it turns a scalar score into a failure map, and the map is what a curriculum needs as input. The Best@N-plus-verifier pattern transfers as a data-selection device wherever a calibrated verifier exists. The composite-prompt idea is the most speculative of the three, because its value depends on the verifier staying calibrated off-distribution.

### 5.2. Limitations and positioning

Novelty is the axis on which we pay for functional focus. Novelty-Hard sits at 27.7–34.0%, below diversity-oriented systems such as ESM3 (73.70), Chroma (59.69) and Qwen3.5-27B (77.93), whose recovery is 19.20%, 0.02% and 0.47%. We treat this as a deliberate trade rather than a defect, and largely a computational one: novelty is defined against the full integrated UniProt reference set, so scoring it requires a similarity search over that entire database for every candidate, a cost that dominates the reward computation inside an RL loop and cannot be replaced by a cheap surrogate in our pipeline. Novelty therefore enters the report as a measured outcome of every checkpoint, not as a term inside the reward. Within the wider ecosystem of foundation models, vertically integrated drug design, and optimization platforms, this work sits between the first two. Its contribution is a sequence collection, a defect-indexed curriculum, and an evaluation protocol, and its most durable asset is the protocol: it turns a single benchmark score into a per-knowledge-point failure map that can direct the next round of synthesis.

## 6. Conclusion

The goal of this work is to raise the protein-design capability of an autoregressive language model, and it pursues that goal along two routes that can be built and iterated on: a data pipeline that produces annotation-paired design supervision at scale, and a reinforcement-learning route that turns design quality into a reward the model can be trained against. Applied to Qwen3.5-9B, the two routes yield **ProtScribe**, a 9B model that turns a functional description into a protein sequence. On the ProteinArena design benchmark it attains the highest reported InterPro recovery, together with high structural confidence and low repetition, and it pays for that combination in novelty—a trade we report rather than fold away. The reward rises through both RL stages, the later stage contributing most on the prompts where the baseline model was weakest, and reporting validity, structure, function and novelty as separate axes is what makes these trade-offs visible at all.

## Acknowledgements

This work was supported by Shanghai Artificial Intelligence Laboratory. We thank the AMix team^3^ for providing support with the ProteinArena-related datasets.

### A. Training and inference configuration

Table 4 summarizes the training and sampling configuration used for all checkpoints reported in this paper.

**Table 4.** | Training and sampling configuration of the reported checkpoints.

| Item | Setting |
|---|---|
| Backbone | Qwen3.5-9B, continued pretraining on the 60B-token corpus |
| Sequence packing | 16,384 tokens per packed sequence |
| Supervised fine-tuning | learning rate 5 × 10<sup>−5</sup>, batch size 64 |
| RL stage 1 | 74k retrieval-conditioned prompts |
| RL stage 2 | 161k compositional prompts |
| Decoding | temperature 0.6, top-*p* 0.95, max_tokens=2048, ten candidates per prompt |
| Validity test | 20-standard-amino-acid alphabet, 1 ≤ \|*x*\| ≤ 1024 |

Every design evaluation covers all 870 prompts. Sequence validity is computed over all generated candidates; mean pLDDT, InterPro recovery and novelty are computed over the candidates that pass the validity checks, with equal weight per candidate, and a prompt’s mean is never averaged over prompts. InterPro recovery is defined for prompts whose reference carries at least one annotated domain.

### B. Archived diagnostic: predicted-fold quality of the annotated base

The annotated base relies on machine-generated labels, which raises the question of whether TrEMBL-derived sequences carry the structural regularity that PDB chains do. On a balanced sample the two sources are close (79.7 versus 78.2 mean pLDDT), which is enough to justify machine-annotated sequences as pretraining substrate and not enough to treat the two sources as equivalent. The sample is small, deliberately balanced, and says nothing about the tail of the distribution.

**Figure 10.**
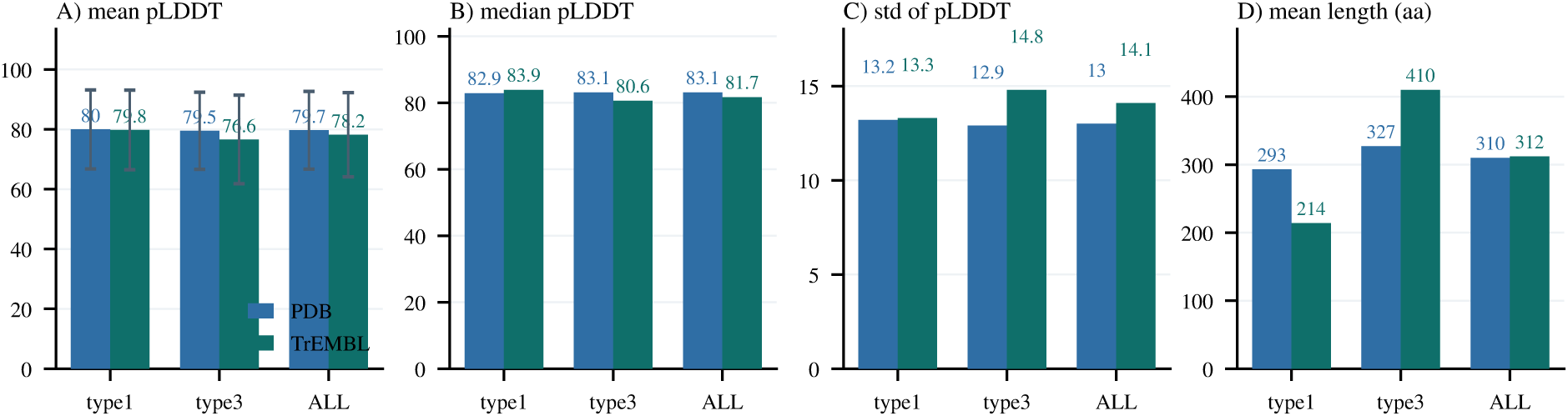
| ESMFold pLDDT for PDB-sourced versus TrEMBL-sourced design training data, redrawn from the summary statistics of the archived six-panel figure (n=100 per source, length 30–1000 aa, stratified sampling): (a) mean pLDDT with one standard deviation, (b) median, (c) spread, and (d) mean sequence length for the two subgroups and the pooled group. The archived version reported these numbers as a table in its sixth panel; they are plotted here instead. Pooled means are 79.7 and 78.2, and the gap is concentrated in the type3 subgroup (79.5 against 76.6) rather than in type1 (80.0 against 79.8), where the two sources differ little but the TrEMBL sequences are shorter (214 against 293 aa). The sample is balanced 50/50 by construction, not a population proportion, and pLDDT is not experimental validation. The subgroups are the two sequence-producing task families of the annotated base: type1 is forward design, where a prompt carries one requirement set, and type3 is composite design, where it carries the full combination of a protein’s annotations; reverse-identification tasks do not appear because they produce text rather than sequences.

### C. Distribution diagnostics: cluster layout and mixture projection

Fig. 11(a) and Fig. 11(b) are read together. The cluster layout documents the object the stratified sampler operates on; the mixture projection documents what the sampled rows look like once rendered as tasks. In panel (b), the design and reverse families occupy distinguishable regions and the two dominant IPR-typed views form the bulk of the central mass, the visual counterpart of the 71.1% row share reported in the main text. The panel does not show functional coverage: IPR-label coverage is not sequence-space coverage, and the stratified quotas are not a uniform random sample of TrEMBL.

**Figure 11.**
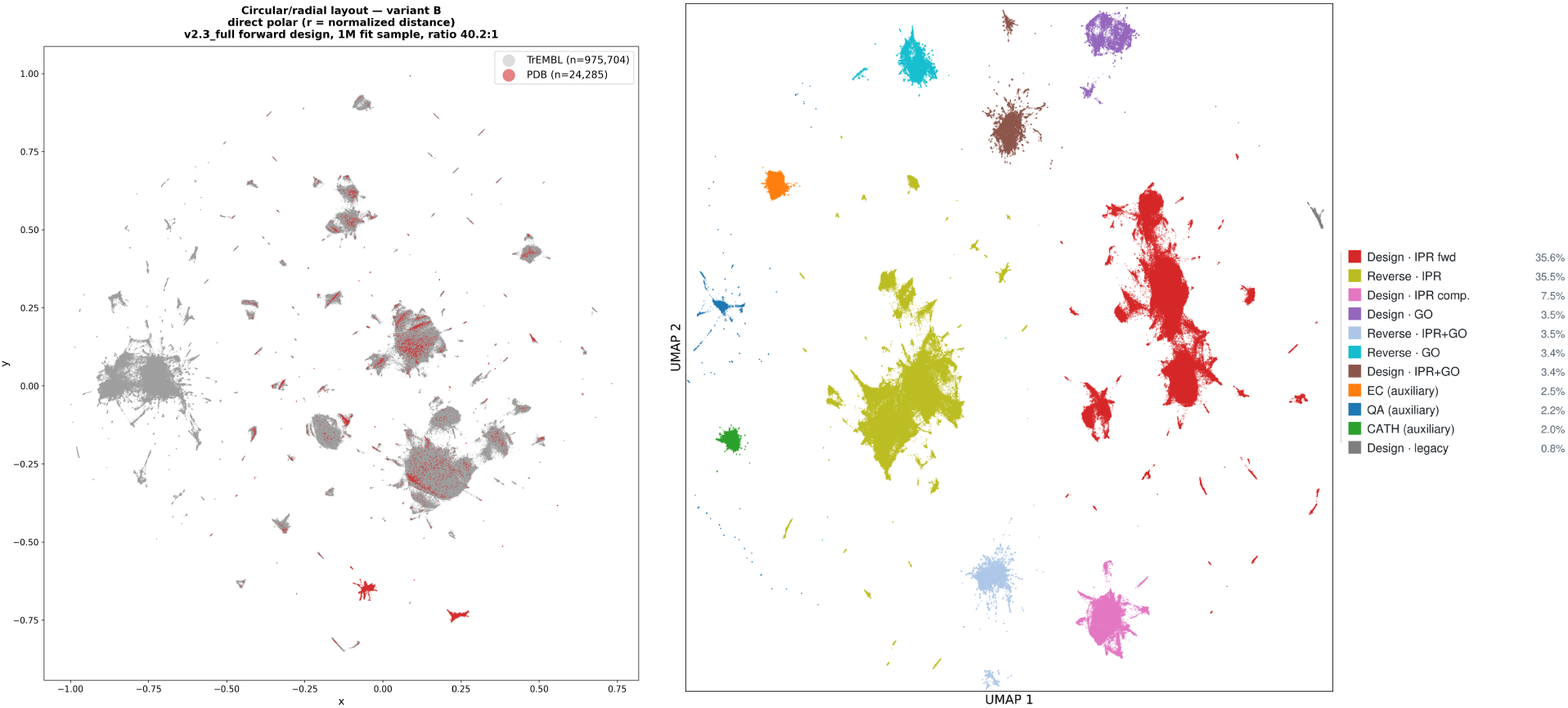
| Two distribution diagnostics, side by side. (a) Archived circular layout of the clustered sequence space showing cluster structure only, not a measure of functional coverage. (b) Projection of the annotated training mixture (proportional sample of 798,286 rows from 28.32M), computed from word 1–2-gram hashing, amino-acid composition and task one-hot features, reduced by SVD(50) and UMAP with cosine distance; the legend lists the eleven views with their row shares. Neither panel carries biological evidence; both document how the corpus is organised.

### D. Chain-of-thought supervision on the PDFBench keyword-guided task

This appendix reports a complementary variant of the supervised stage, ProtScribe-CoT, which trains the policy to imitate an explicit chain of reasoning [32] rather than only a winning sequence. Fine-tuning data is rendered from the PDFBench training set [4], whose keyword-guided tasks condition de novo sequence generation on Gene Ontology (GO) functional keywords [33], InterPro domain annotations [18], or both. Each example is a single-turn QA pair whose reasoning trace is written into the model’s thinking field, and the visible answer is kept to the final sequence. For GO-conditioned tasks the trace is a design rationale assembled from the textual definitions of the requested GO terms. It restates the goal, interprets each requested function in structural terms, integrates the constraints into an overall architecture, and closes with an explicit decision on fold class and surface layout. For domain-conditioned tasks the trace decomposes the sequence into non-overlapping segments ordered from the narrowest InterPro annotation outward, materializes each segment as one variable in an assignment chain, and obtains the full sequence as the concatenation of the chain variables. Every trace is rendered programmatically from the database annotations with no LLM in the loop, so each statement in a trace is entailed by the annotation it was rendered from and the supervision is fully verifiable. Training is standard supervised fine-tuning initialized from the continued-pretraining checkpoint of the main trajectory, and the reasoning supervision is the only change.

Table 5 merges the three keyword-guided test subsets of PDFBench into one comparison, and Fig. 12 plots the same rows as one radar per keyword block. Natural sequences recover their own annotations by construction, so they bound every language-alignment column from above and are left out of the ranking. Among the models, ProtScribe-CoT has the best ProTrek score and the best IPR and GO recovery in every block, with IPR recovery of 45.84, 71.91 and 72.44 against at most 35.21 for any other model, and it keeps Rep-5 below one percent in every block. The lead is paid for on the structural axis, where the strongest folding baselines hold three to seven more pLDDT points, though ProtScribe-CoT still holds 69.7 to 70.9 pLDDT, far above every frontier LLM in the table. ProteinDT and Qwen3.5-4B invert the trade, heading the novelty and diversity columns while recovering little of the required annotations, the coverage-versus-exploration trade of Section 5.2 in its purest form. GPT-5.6sol moves the other way, second in GO recovery in every block at 52.79, 42.44 and 41.69, but pays for the coverage with 44.0 to 55.6 pLDDT and mid-table novelty and diversity, so no frontier LLM in the table pairs substantial recovery with competitive folding.

**Figure 12.**
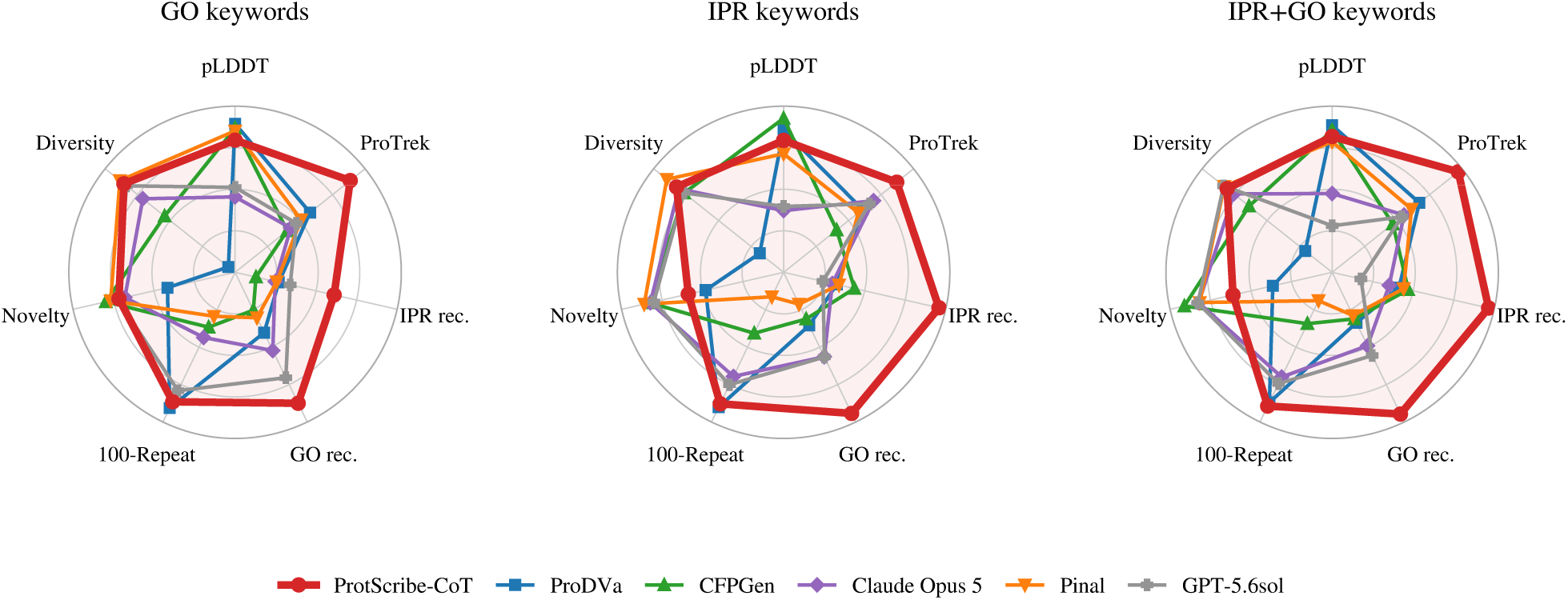
| Radar profiles of six systems from Table 5, one panel per keyword block. The seven axes are pLDDT (30–80), ProTrek (0–25), IPR recovery (0–75), GO recovery (0–75), Repeat inverted as 100 minus Repeat (80–100), Novelty (0–60) and Diversity (40–95). Every axis uses its own scale, the ranges are shared across the three panels, and larger is better on every axis. ProtScribe-CoT is drawn heavier. The plotted values are those of Table 5 with no resampling.

Fig. 13 shows one trace the fine-tuned model produced on the GO+IPR test subset. The chain keeps the format of the domain-conditioned supervision. It starts at the narrowest requested annotation, extends the current span on one or both flanks at each step, and expanding the final variable by concatenation returns the visible answer exactly.

**Table 5.**
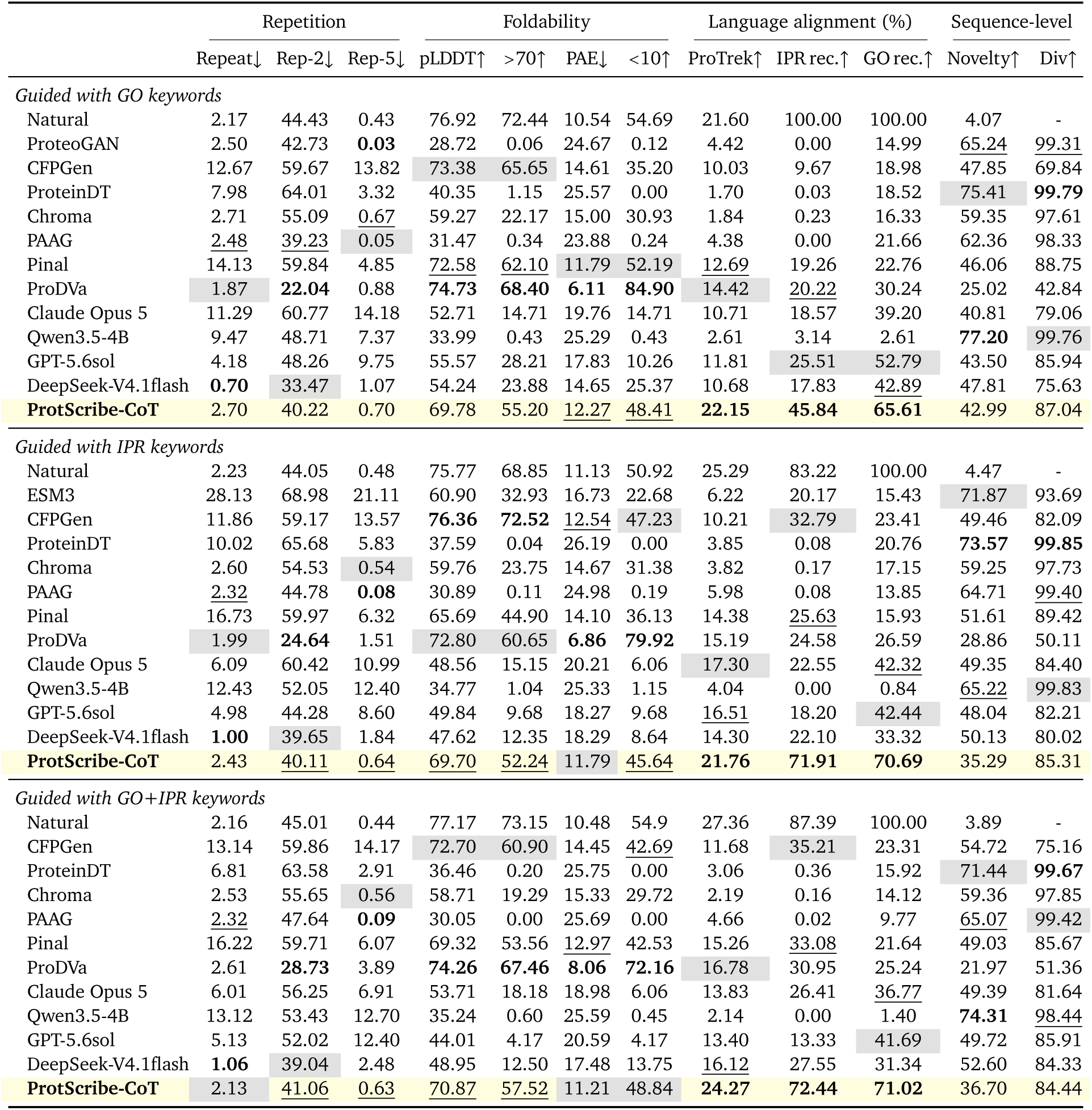
| ProtScribe-CoT on the PDFBench keyword-guided task. All metrics are on a 0–100 scale and are computed following PDFBench [4]. The three blocks are the GO-conditioned (693 prompts), IPR-conditioned (870) and dual-conditioned (674) test subsets. Natural (the benchmark’s natural-sequence reference), ProteoGAN, ESM3, CFPGen, ProteinDT, Chroma, PAAG, ProDVa and Pinal quote the results reported in the PDFBench paper, and the remaining rows were evaluated by us on the same subsets, with Claude Opus 5 (1110) measured on 10 November 2026. Within each block, bold marks the best value in a metric column, the shaded cell the second best, and the underlined value the third, with the Natural reference left out of the ranking. A dash marks a value the benchmark does not report.

|  | Repetition |  |  | Foldability |  |  |  | Language alignment (%) |  |  | Sequence-level |  |
| Repeat↓ | Rep-2↓ | Rep-5↓ | pLDDT↑ | >70↑ | PAE↓ | <10↑ | ProTrek↑ | IPR rec.↑ | GO rec.↑ | Novelty↑ | Div↑ |
|---|---|---|---|---|---|---|---|---|---|---|---|---|
| *Guided with GO keywords* |  |  |  |  |  |  |  |  |  |  |  |  |
| Natural | 2.17 | 44.43 | 0.43 | 76.92 | 72.44 | 10.54 | 54.69 | 21.60 | 100.00 | 100.00 | 4.07 | - |
| ProteoGAN | 2.50 | 42.73 | **0.03** | 28.72 | 0.06 | 24.67 | 0.12 | 4.42 | 0.00 | 14.99 | 65.24 | 99.31 |
| CFPGen | 12.67 | 59.67 | 13.82 | 73.38 | 65.65 | 14.61 | 35.20 | 10.03 | 9.67 | 18.98 | 47.85 | 69.84 |
| ProteinDT | 7.98 | 64.01 | 3.32 | 40.35 | 1.15 | 25.57 | 0.00 | 1.70 | 0.03 | 18.52 | 75.41 | **99.79** |
| Chroma | 2.71 | 55.09 | 0.67 | 59.27 | 22.17 | 15.00 | 30.93 | 1.84 | 0.23 | 16.33 | 59.35 | 97.61 |
| PAAG | 2.48 | 39.23 | 0.05 | 31.47 | 0.34 | 23.88 | 0.24 | 4.38 | 0.00 | 21.66 | 62.36 | 98.33 |
| Pinal | 14.13 | 59.84 | 4.85 | 72.58 | 62.10 | 11.79 | 52.19 | 12.69 | 19.26 | 22.76 | 46.06 | 88.75 |
| ProDVa | 1.87 | **22.04** | 0.88 | **74.73** | **68.40** | **6.11** | **84.90** | 14.42 | 20.22 | 30.24 | 25.02 | 42.84 |
| Claude Opus 5 | 11.29 | 60.77 | 14.18 | 52.71 | 14.71 | 19.76 | 14.71 | 10.71 | 18.57 | 39.20 | 40.81 | 79.06 |
| Qwen3.5-4B | 9.47 | 48.71 | 7.37 | 33.99 | 0.43 | 25.29 | 0.43 | 2.61 | 3.14 | 2.61 | **77.20** | 99.76 |
| GPT-5.6sol | 4.18 | 48.26 | 9.75 | 55.57 | 28.21 | 17.83 | 10.26 | 11.81 | 25.51 | 52.79 | 43.50 | 85.94 |
| DeepSeek-V4.1flash | **0.70** | 33.47 | 1.07 | 54.24 | 23.88 | 14.65 | 25.37 | 10.68 | 17.83 | 42.89 | 47.81 | 75.63 |
| **ProtScribe-CoT** | 2.70 | 40.22 | 0.70 | 69.78 | 55.20 | 12.27 | 48.41 | **22.15** | **45.84** | **65.61** | 42.99 | 87.04 |
| *Guided with IPR keywords* |  |  |  |  |  |  |  |  |  |  |  |  |
| Natural | 2.23 | 44.05 | 0.48 | 75.77 | 68.85 | 11.13 | 50.92 | 25.29 | 83.22 | 100.00 | 4.47 | - |
| ESM3 | 28.13 | 68.98 | 21.11 | 60.90 | 32.93 | 16.73 | 22.68 | 6.22 | 20.17 | 15.43 | 71.87 | 93.69 |
| CFPGen | 11.86 | 59.17 | 13.57 | **76.36** | **72.52** | 12.54 | 47.23 | 10.21 | 32.79 | 23.41 | 49.46 | 82.09 |
| ProteinDT | 10.02 | 65.68 | 5.83 | 37.59 | 0.04 | 26.19 | 0.00 | 3.85 | 0.08 | 20.76 | **73.57** | **99.85** |
| Chroma | 2.60 | 54.53 | 0.54 | 59.76 | 23.75 | 14.67 | 31.38 | 3.82 | 0.17 | 17.15 | 59.25 | 97.73 |
| PAAG | 2.32 | 44.78 | **0.08** | 30.89 | 0.11 | 24.98 | 0.19 | 5.98 | 0.08 | 13.85 | 64.71 | 99.40 |
| Pinal | 16.73 | 59.97 | 6.32 | 65.69 | 44.90 | 14.10 | 36.13 | 14.38 | 25.63 | 15.93 | 51.61 | 89.42 |
| ProDVa | 1.99 | **24.64** | 1.51 | 72.80 | 60.65 | **6.86** | **79.92** | 15.19 | 24.58 | 26.59 | 28.86 | 50.11 |
| Claude Opus 5 | 6.09 | 60.42 | 10.99 | 48.56 | 15.15 | 20.21 | 6.06 | 17.30 | 22.55 | 42.32 | 49.35 | 84.40 |
| Qwen3.5-4B | 12.43 | 52.05 | 12.40 | 34.77 | 1.04 | 25.33 | 1.15 | 4.04 | 0.00 | 0.84 | 65.22 | 99.83 |
| GPT-5.6sol | 4.98 | 44.28 | 8.60 | 49.84 | 9.68 | 18.27 | 9.68 | 16.51 | 18.20 | 42.44 | 48.04 | 82.21 |
| DeepSeek-V4.1flash | **1.00** | 39.65 | 1.84 | 47.62 | 12.35 | 18.29 | 8.64 | 14.30 | 22.10 | 33.32 | 50.13 | 80.02 |
| **ProtScribe-CoT** | 2.43 | 40.11 | 0.64 | 69.70 | 52.24 | 11.79 | 45.64 | **21.76** | **71.91** | **70.69** | 35.29 | 85.31 |
| *Guided with GO+IPR keywords* |  |  |  |  |  |  |  |  |  |  |  |  |
| Natural | 2.16 | 45.01 | 0.44 | 77.17 | 73.15 | 10.48 | 54.9 | 27.36 | 87.39 | 100.00 | 3.89 | - |
| CFPGen | 13.14 | 59.86 | 14.17 | 72.70 | 60.90 | 14.45 | 42.69 | 11.68 | 35.21 | 23.31 | 54.72 | 75.16 |
| ProteinDT | 6.81 | 63.58 | 2.91 | 36.46 | 0.20 | 25.75 | 0.00 | 3.06 | 0.36 | 15.92 | 71.44 | **99.67** |
| Chroma | 2.53 | 55.65 | 0.56 | 58.71 | 19.29 | 15.33 | 29.72 | 2.19 | 0.16 | 14.12 | 59.36 | 97.85 |
| PAAG | 2.32 | 47.64 | **0.09** | 30.05 | 0.00 | 25.69 | 0.00 | 4.66 | 0.02 | 9.77 | 65.07 | 99.42 |
| Pinal | 16.22 | 59.71 | 6.07 | 69.32 | 53.56 | 12.97 | 42.53 | 15.26 | 33.08 | 21.64 | 49.03 | 85.67 |
| ProDVa | 2.61 | **28.73** | 3.89 | **74.26** | **67.46** | **8.06** | **72.16** | 16.78 | 30.95 | 25.24 | 21.97 | 51.36 |
| Claude Opus 5 | 6.01 | 56.25 | 6.91 | 53.71 | 18.18 | 18.98 | 6.06 | 13.83 | 26.41 | 36.77 | 49.39 | 81.64 |
| Qwen3.5-4B | 13.12 | 53.43 | 12.70 | 35.24 | 0.60 | 25.59 | 0.45 | 2.14 | 0.00 | 1.40 | **74.31** | 98.44 |
| GPT-5.6sol | 5.13 | 52.02 | 12.40 | 44.01 | 4.17 | 20.59 | 4.17 | 13.40 | 13.33 | 41.69 | 49.72 | 85.91 |
| DeepSeek-V4.1flash | **1.06** | 39.04 | 2.48 | 48.95 | 12.50 | 17.48 | 13.75 | 16.12 | 27.55 | 31.34 | 52.60 | 84.33 |
| **ProtScribe-CoT** | 2.13 | 41.06 | 0.63 | 70.87 | 57.52 | 11.21 | 48.84 | **24.27** | **72.44** | **71.02** | 36.70 | 84.44 |

**Figure 13.**
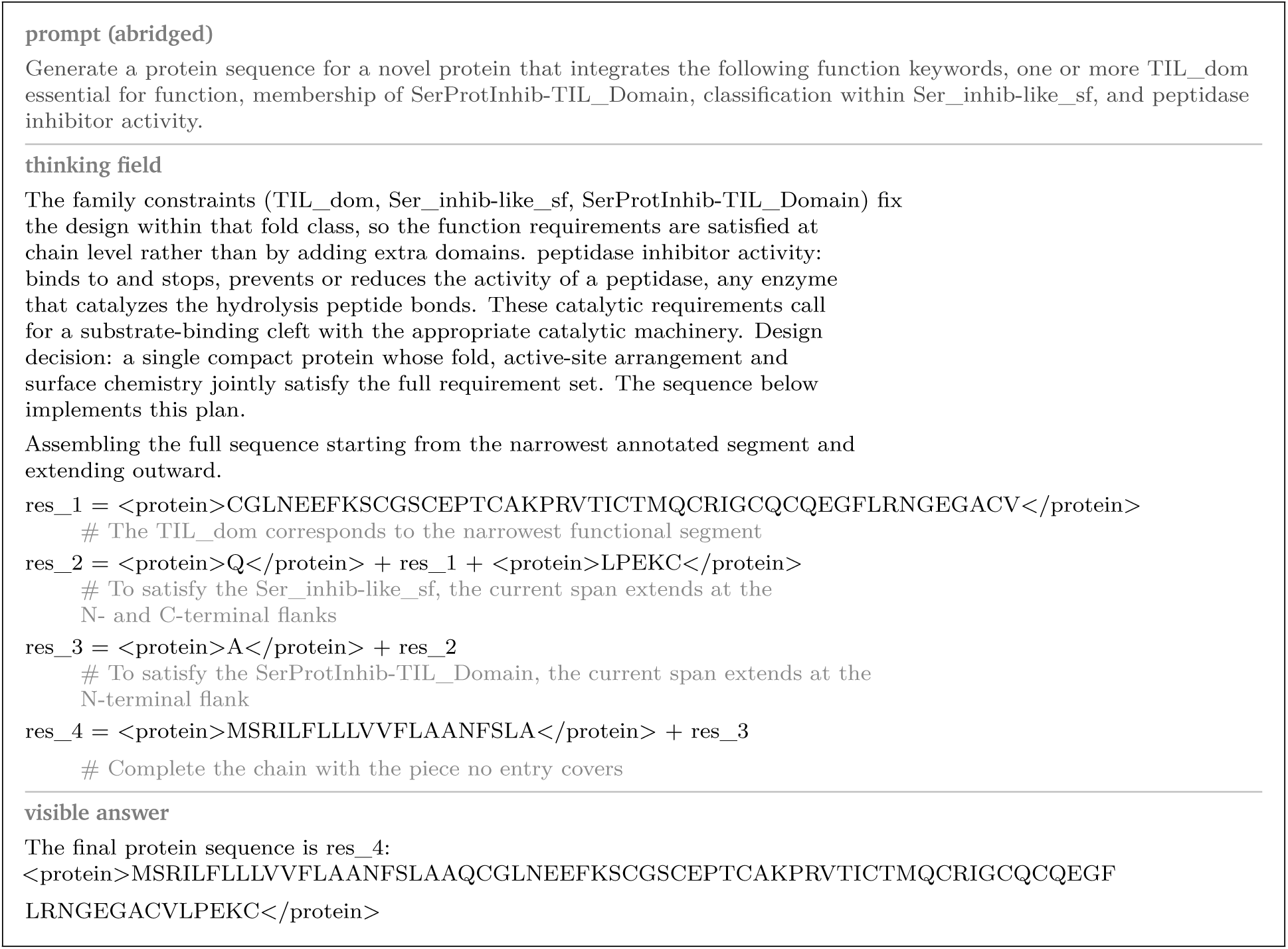
| A reasoning trace from ProtScribe-CoT on the GO+IPR test subset. The prompt asks for a peptidase inhibitor carrying a TIL domain. The thinking field restates the requested function and grows the answer outward from the core segment res_1, the grey comments quote the annotation that motivates each extension, and the visible answer is the final chain variable. Line breaks are added, the wording is the model’s unmodified output. Expanding res_4 by concatenation reproduces the 75-residue answer exactly, and the answer recovers the requested InterPro and GO annotations.

### E. Training data formats for structure of thought

The structure-of-thought variant (Section 3.5) is trained on two record types. This appendix shows the wiki pretraining record; the supervised design record is quoted next to the objective in Section 3.5.

#### Wiki pretraining record

The keyword-guided corpus is rendered as a wiki page rather than as a prompt-answer pair. Two records follow, one from Swiss-Prot and one from TrEMBL; the sequence and the structure trace are elided in the middle, the head and tail are verbatim, and each record closes with the end-of-turn token.

**example 1, Swiss-Prot entry (401 aa)**

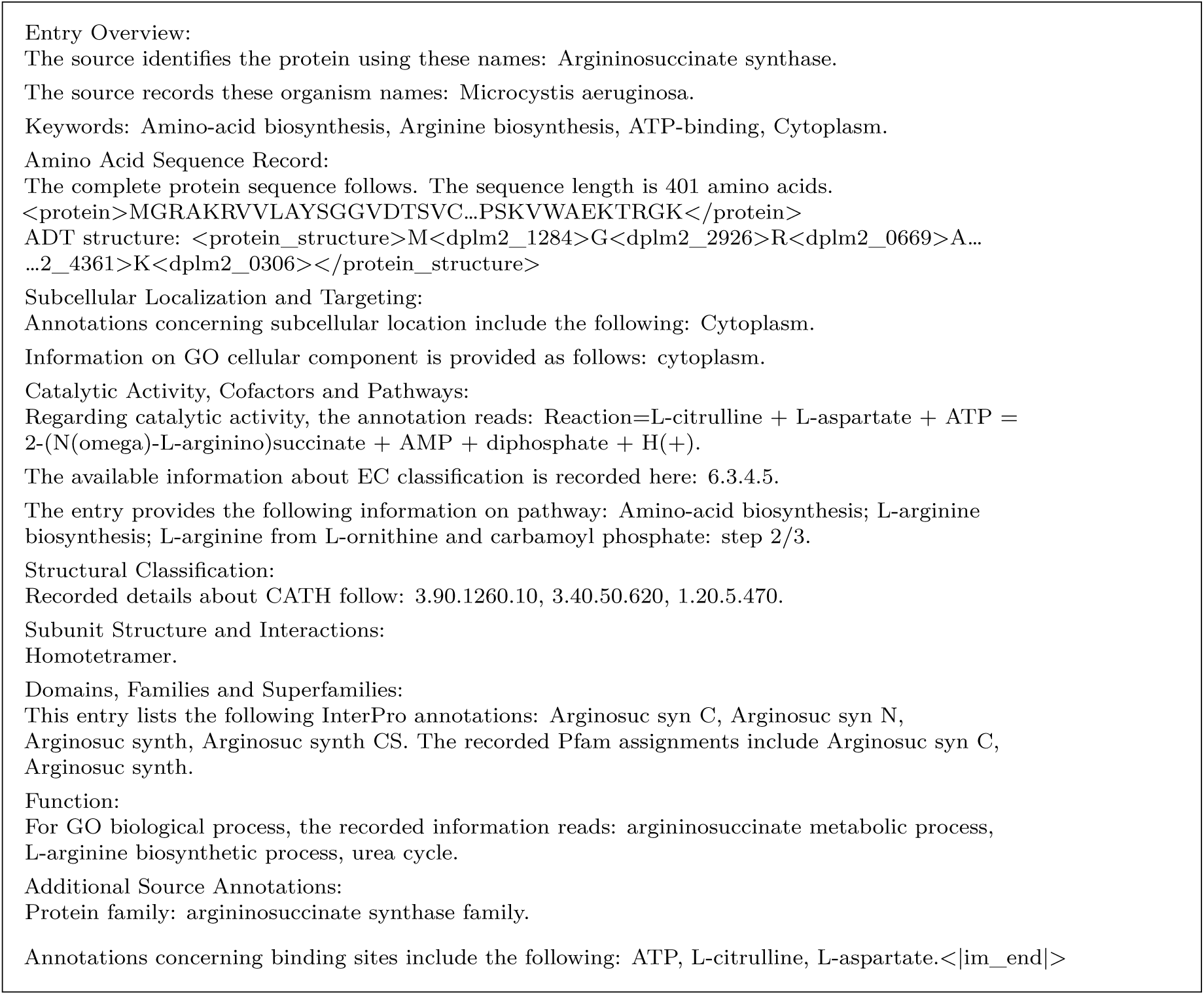

**example 2, TrEMBL entry (382 aa)**

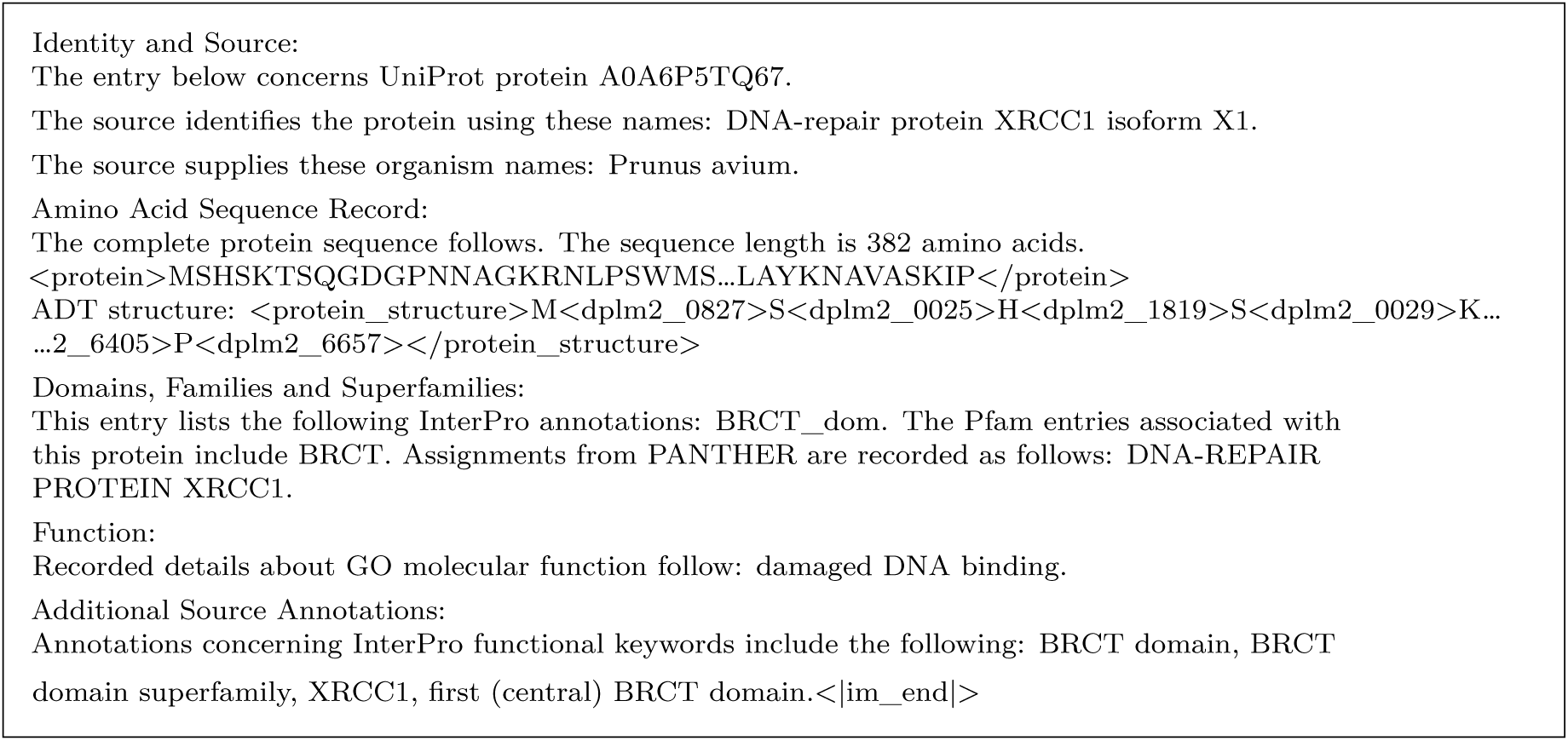

### F. Temperature sweep for ProtScribe-SoT

Decoding temperature trades structural and functional quality against validity and repetition. We swept six values on the same benchmark protocol (870 prompts, ten candidates each) for ProtScribe-SoT, and evaluated every setting with the same metrics as Table 2.

**Figure 14.**
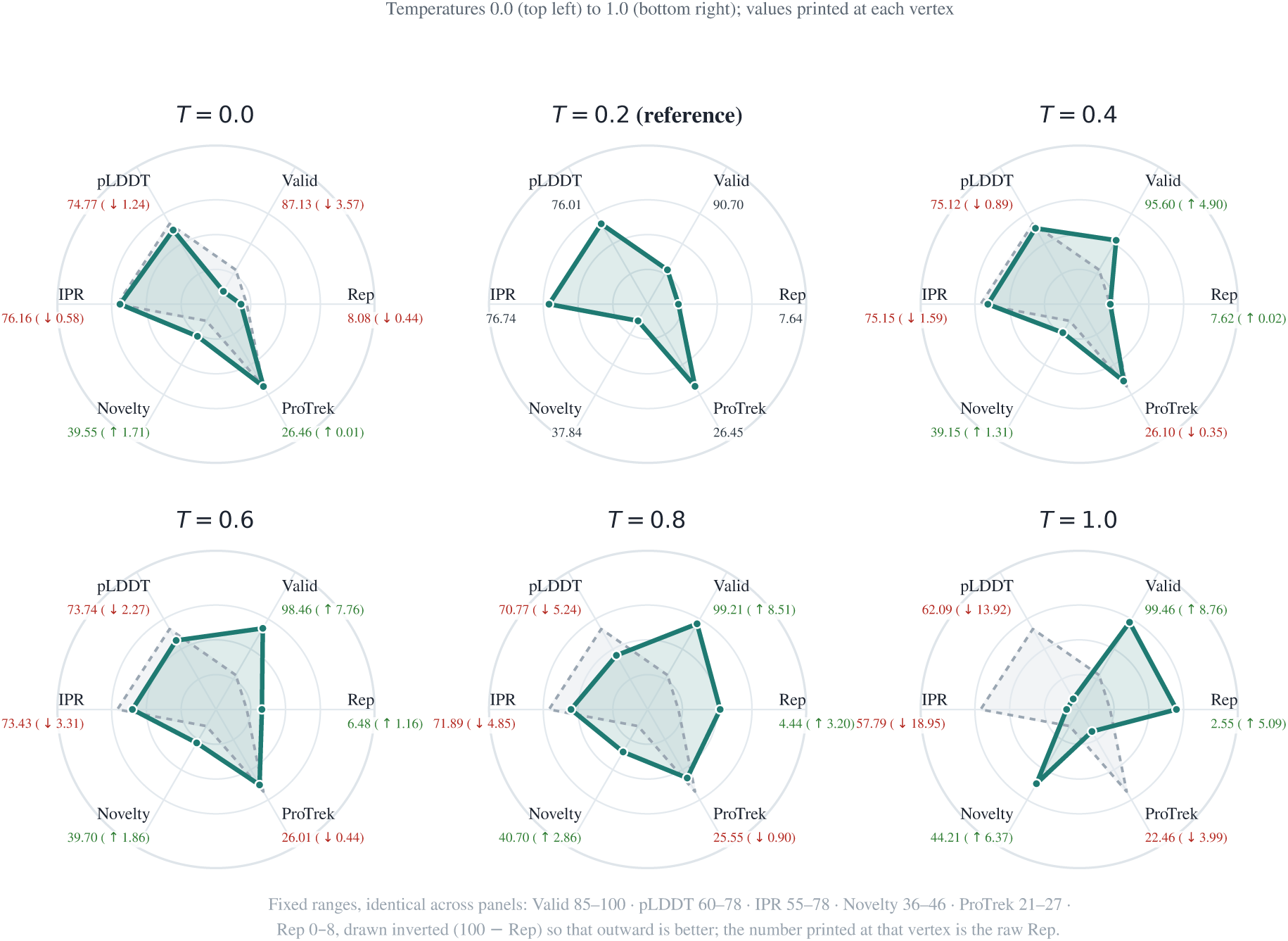
| Validation, structural, functional and diversity axes as a function of decoding temperature. One panel per temperature, every axis on the same fixed range across panels so that the six polygons are directly comparable. Under each axis name the panel prints that axis value and, outside the reference panel, its change against *T* = 0.2 in parentheses (for example 26.46 (↑ 0.01)): green with an upward arrow when the change is an improvement, red with a downward arrow when it is not. The *T* = 0.2 panel itself shows absolute values only, and its grey dashed polygon repeats in every other panel as the comparison outline. The axis order, clockwise from the top right, is Valid, pLDDT, IPR, Novelty, ProTrek and Rep; repetition is drawn inverted (100 − Rep) so that a larger polygon is better on all six axes, while the number printed at that vertex is the raw Rep value. Exact values are listed in Table 6.

Three regimes are visible. Below *T* = 0.4 the model is at its structural and functional best— mean pLDDT peaks at 76.01 and InterPro recovery at 76.74%—but it pays in validity (87–91% of candidates pass the alphabet and length test) and in repetition, which stays above 7.6. Between *T* = 0.4 and *T* = 0.8 validity climbs by 3.6 points while recovery and pLDDT give up about three and four points respectively, and repetition halves. Beyond *T* = 0.8 the trade becomes unfavourable: validity gains another 0.25 points, but pLDDT drops to 62.09 and recovery to 57.79%, a loss of fourteen and nineteen points against the optimum.

Novelty behaves differently from the other axes. It is almost flat (37.8–40.7) across the four intermediate temperatures, and its only real increase—to 44.21 at *T* = 1.0—coincides with the collapse in structure and function. The extra novelty at high temperature is therefore not a capability the model acquired; it is what remains when the output stops being a coherent protein, which is the same reading we apply to the high-novelty baselines of Table 2.

**Table 6.**
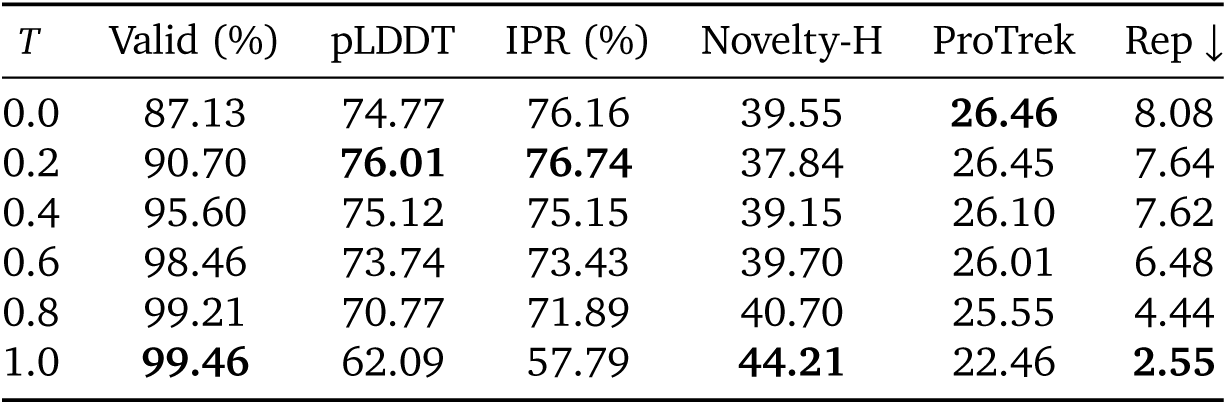
| Temperature sweep for ProtScribe-SoT. Same 870 prompts and ten candidates per prompt at every temperature. All columns on a 0–100 scale, Rep lower is better.

| *T* | Valid (%) | pLDDT | IPR (%) | Novelty-H | ProTrek | Rep ↓ |
|---|---|---|---|---|---|---|
| 0.0 | 87.13 | 74.77 | 76.16 | 39.55 | **26.46** | 8.08 |
| 0.2 | 90.70 | **76.01** | **76.74** | 37.84 | 26.45 | 7.64 |
| 0.4 | 95.60 | 75.12 | 75.15 | 39.15 | 26.10 | 7.62 |
| 0.6 | 98.46 | 73.74 | 73.43 | 39.70 | 26.01 | 6.48 |
| 0.8 | 99.21 | 70.77 | 71.89 | 40.70 | 25.55 | 4.44 |
| 1.0 | **99.46** | 62.09 | 57.79 | **44.21** | 22.46 | **2.55** |

Repetition moves in the opposite direction to quality throughout: the lowest-validity setting is the most repetitive (8.08 at *T* = 0.0) and the highest-validity setting the least (2.55 at *T* = 1.0). A deterministic decoder concentrates on a few high-probability continuations, so its candidates share motifs and their 2- and 5-gram statistics look repetitive even when the sequences are valid.

The sweep is not a substitute for the curriculum. Temperature only reweights the distribution the checkpoint has already learned, so it moves along the trade-off without changing which requirements the model can satisfy; that is why Table 2 quotes a single operating point rather than the maximum over temperatures. For deployment the useful range is *T* = 0.2–0.4 when functional recovery matters and *T* = 0.6 when validity dominates.

### G. Design examples

Each entry gives the full text of one of the six design prompts in Fig. 15, sorted by task number.

**Figure 15.**
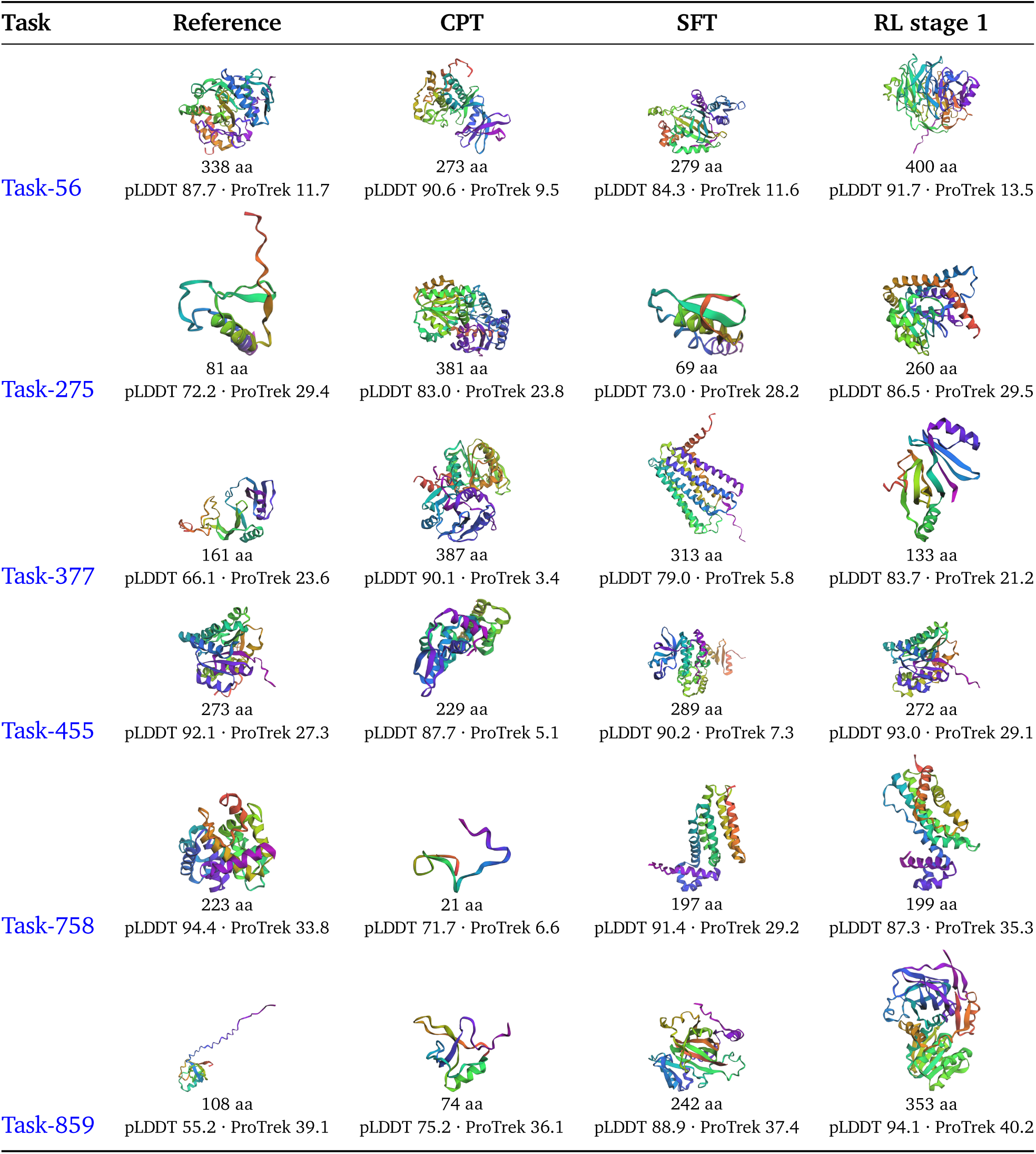
| Six design prompts, one per row. The reference stays on the left; the three candidates are superposed on it and ordered by increasing ProTrek score. Under each structure: sequence length, then mean pLDDT and the pair-level ProTrek score of that sequence against the prompt. ProTrek values use the benchmark scorer and are unstable for prompts with few InterPro requirements, so numerical order does not imply a biological-function ranking. Among these six prompts, the selected SFT candidate had a higher pLDDT than the selected RL stage 1 candidate in five cases. Prompt labels link to the prompt texts in this appendix.

**Task-56.** Design a novel protein sequence that satisfies the following descriptions: 1. Sequence belonging to Haem-dependent oxidative N-demethylase, alpha subunit-like (family).

**Task-275.** Design a novel protein sequence that satisfies the following descriptions: 1. Domain(s): Kazal domain for biological function; 2. Structurally classified within Kazal domain superfamily (homologous superfamily).

**Task-377.** Design a novel protein sequence that satisfies the following descriptions: 1. Domain(s): Vicinal oxygen chelate (VOC), core domain, Glyoxalase/fosfomycin resistance/dioxygenase domain for biological function; 2. Sequence belonging to Cadmium-induced response protein, ArsI/CadI-like (family); 3. Structurally classified within Glyoxalase/Bleomycin resistance protein/Dihydroxybiphenyl dioxygenase (homologous superfamily).

**Task-455.** Design a novel protein sequence that satisfies the following descriptions: 1. Sequence belonging to Short-chain dehydrogenase/reductase SDR (family); 2. Structurally classified within NAD(P)-binding domain superfamily (homologous superfamily); 3. Conserved site(s): Short-chain dehydrogenase/reductase, conserved site.

**Task-758.** Design a novel protein sequence that satisfies the following descriptions: 1. Domain(s): HhH-GPD domain for biological function; 2. Structurally classified within Helix-hairpin-helix, base-excision DNA repair, C-terminal, DNA glycosylase (homologous superfamily); 3. Conserved site(s): Endonuclease III-like, iron-sulphur cluster loop motif.

**Task-859.** Design a novel protein sequence that satisfies the following descriptions: 1. Sequence belonging to Class I Hydrophobin (family); 2. Conserved site(s): Class I Hydrophobin, conserved site.

## Footnotes

1 Public training curves for both RL stages: https://swanlab.cn/@Hanlard_ZH_PCL/ProtScribe-2Stage-RL-Public/v1/392wng/runs

2 The Claude reference was measured on 13 August 2026. In our own evaluation, we observed refusals from later Claude versions on some of the life-science prompts we tested.

3 https://amix-bio.github.io/

